# Targeted degradation of a bacterial metaeffector by the host proteasome restricts intracellular infection

**DOI:** 10.64898/2026.12.28.777131

**Authors:** Giulio Giuliani, João Mello-Vieira, Melissa Bernhardt, Rubina Kazi, Sara Garcia Torres, Thorsten Mosler, Koraljka Husnjak, Felix Weckerle, Chuang Li, Daniel Schator, Henry J. Bailey, Cristian Prieto-Garcia, Adela Vidov, Hubert Hilbi, Zhao-Qing Luo, Mohit Misra, Stephan Göttig, Andreas Schlosser, Ivan Dikic

## Abstract

Intracellular bacterial pathogens deploy effector proteins into host cells to establish a permissive environment for infection. Here, we demonstrate that translocated bacterial effectors can be targeted by the host ubiquitin-proteasome system to restrict infection. We identify the *Legionella pneumophila* metaeffector SidJ as a determinant of intracellular bacterial proliferation and virulence that is susceptible to host-mediated proteasomal degradation. Using the degradation tag (dTAG) system, we harness the endogenous E3 ubiquitin ligase substrate receptor cereblon (CRBN) to selectively degrade translocated, tagged SidJ, leaving its intrabacterial pool unaffected. Targeted degradation of SidJ restricts intracellular bacterial proliferation and reduces infection-induced host cell death. Furthermore, induced degradation of SidJ expressed in human cells promotes HLA class I presentation of a bacterial peptide capable of eliciting peptide-specific CD8⁺ T cell responses *in vitro*. Our findings establish a proof of concept for exploiting the host degradation machinery to disarm intracellular pathogens while potentially enhancing bacterial antigen presentation.

## Introduction

The emergence of antibiotic resistance, coupled with the limited discovery of new antibacterial agents, underscores the need for alternative strategies to combat bacterial infections^1^. An emerging therapeutic concept is targeted protein degradation (TPD), exemplified by the development of bacterial proteolysis-targeting chimeras (bacPROTACs)^2,3^. PROTACs are heterobifunctional small molecules composed of an E3 ligase-binding moiety connected to a warhead that binds a protein of interest (POI)^4^. PROTACs work through a novel event-driven pharmacological mechanism that results in the formation of a ternary complex involving the E3 ligase, the PROTAC and the POI^5^. The induced proximity between the E3 ligase and the POI triggers the polyubiquitination of the latter and its proteasomal degradation^6^. Since the ubiquitin-proteasome system (UPS) is not conserved in prokaryotes, the first generation of bacPROTACs was instead designed to hijack the ClpC1:ClpP1P2 protease of the Gram-positive *Mycobacterium tuberculosis*. This innovative approach allowed the selective degradation of a heterologous protein in *M. tuberculosis* as a proof of concept and then of ClpC1 and ClpC2 themselves through the so-called homo-bacPROTACs^2,3^. Despite these advances, the cell envelope of Gram-negative bacteria remains a major barrier to small-molecule penetration. An alternative is to target bacterial proteins after their translocation into host cells, where they become accessible to the host degradation machinery.

Many bacteria secrete effector proteins into the host cytoplasm that are required for bacterial survival, proliferation and virulence^7,8^, making these proteins attractive targets for intervention at the host–pathogen interface. A prime example is *Legionella pneumophila*, a Gram-negative intracellular pathogen able to secrete more than 330 proteins into the host cytoplasm. These include effectors that rewire host pathways to support bacterial survival and metaeffectors that regulate effector activity^9,10^. SidJ is one of the secreted metaeffectors known to be required for optimal proliferation of *L. pneumophila* in murine cells and in its natural hosts amoebae^11,12^. SidJ is a pseudokinase involved in the bacterial post-translational modification cycle that regulates ubiquitin homeostasis during infection^13^. Upon binding to calmodulin, SidJ inhibits the activity of the SidE effector family through an ATP-dependent glutamylation reaction^14–19^.

Here, we investigate whether the host UPS can be harnessed to eliminate bacterial virulence factors at the host-pathogen interface. We validated SidJ as a target and used the degradation tag (dTAG) system to induce its degradation after translocation into the host cytoplasm. During *L. pneumophila* infection, selective depletion of translocated SidJ restricts intracellular bacterial proliferation and reduces host cell death. As a result of this degradation, SidJ-derived peptides were loaded onto HLA-A molecules and were able to activate CD8^+^ T cells *in vitro*. Together, these findings establish a proof of concept for targeting bacterial effectors using endogenous host degradation machinery, bypassing the bacterial envelope and potentially linking effector elimination with bacterial antigen presentation.

## Results

### SidJ is required for optimal intracellular proliferation and virulence of L. pneumophila in human host cells

It has been reported that the loss of SidJ decreases *L. pneumophila* proliferation in *Acanthamoeba castellanii*, its natural host, and in murine macrophages^11,12^. We confirmed these data in human cells, specifically A549 lung epithelial cells and THP-1-derived macrophages (henceforth referred to simply as macrophages), two relevant cell lines for *L. pneumophila* infection^20,21^. We performed a colony-forming unit (CFU) assay in which the Lp02 wild-type (wt), Lp02 Δ*sidJ* and Lp03 (*dotA^-^*, secretion-deficient) strains were used to infect A549 cells. The Lp02 Δ*sidJ* strain and the negative control Lp03 strain showed a significant defect in intracellular proliferation compared to the Lp02 wt strain (**Fig. 1A**). Although macrophages were shown to be more permissive to Lp02 Δ*sidJ* infection than A549 cells, the intracellular proliferation defect of Lp02 Δ*sidJ* was confirmed in both cell lines by counting the number of *Legionella*-containing vacuoles (LCVs) by immunofluorescence (IF) (**Fig. 1B-C** and **Fig. S1A-B**). By contrast, the strains showed the same growth rate in bacterial medium (**Fig. S1C-D**). These results confirmed that SidJ is important for optimal proliferation of *L. pneumophila* within human cells. We then investigated the role of SidJ in the virulence of *L. pneumophila* in host cells. A high multiplicity of infection (MOI) decreased the viability of A549 cells, assessed by a resazurin-based assay and a Trypan Blue assay, while the Δ*sidJ* strain had a negligible effect (**Fig.1D** and **Fig. S1E**). We sought to validate these findings using the larvae of *Galleria mellonella*, a model organism used for survival studies following *L. pneumophila* infection^22–24^. The larvae were injected with PBS or with the Lp02 strain carrying the pZL507 plasmid, Lp02 Δ*sidJ* (pZL507) and Lp03 (pZL507) strains. The survival of the larvae was monitored daily for three days (**Fig. 1E**). Both the Lp02 Δ*sidJ* (pZL507) and the negative control Lp03 (pZL507) strains had a significantly lower larval mortality than larvae infected with Lp02 (pZL507) at every analyzed time point. No mortality was observed in the control larvae injected with PBS. This experiment confirmed, in a model organism, that SidJ contributes to the pathogenicity of *L. pneumophila*.

**Figure 1.**
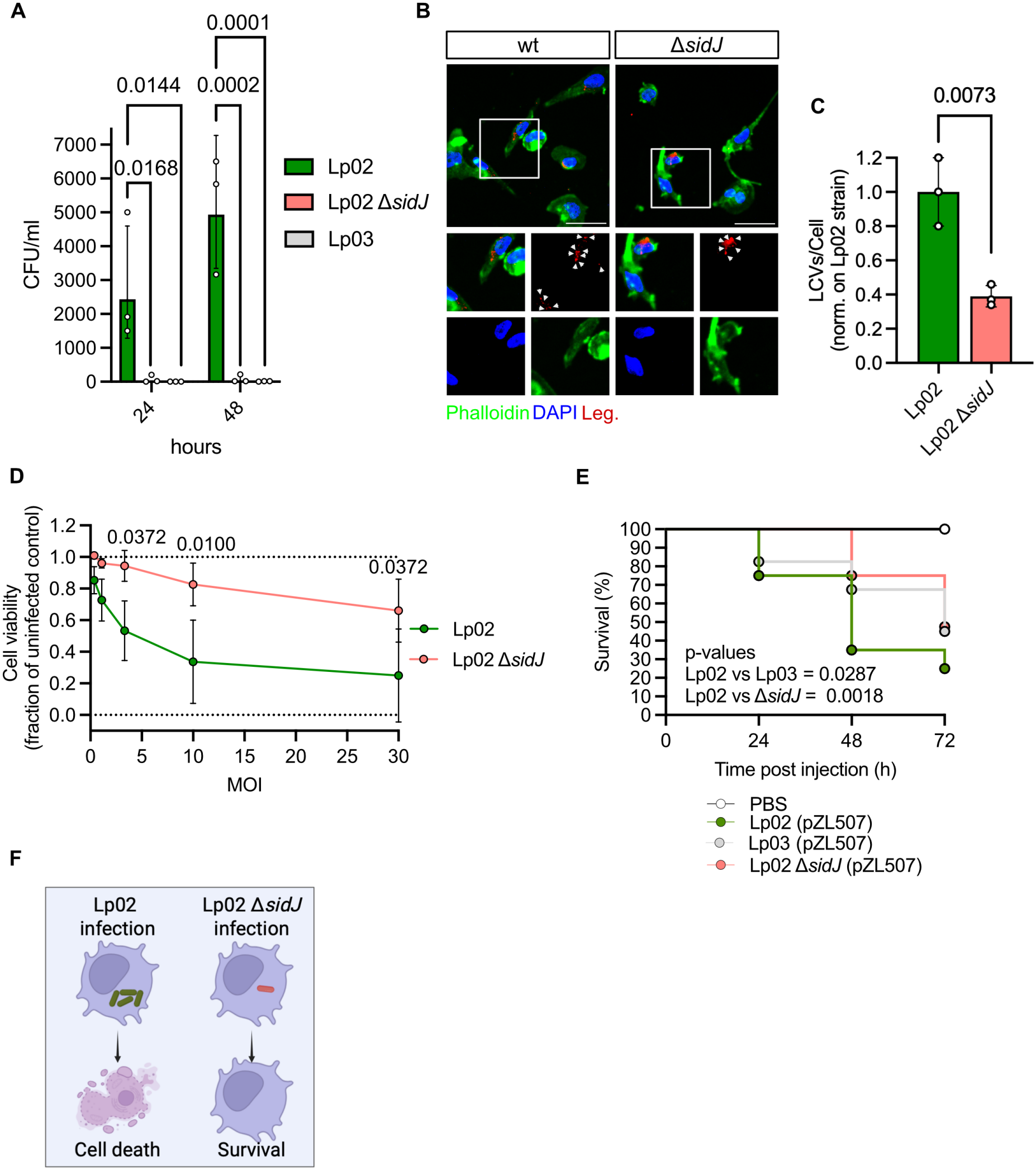
*L. pneumophila* requires SidJ for its proliferation inside host cells. (A) A549 cells infected with Lp02, Lp02 Δ*sidJ* and secretion-deficient Lp03 (pZL507) (MOI of 1) in gentamicin-containing medium. CFU assay was performed at 24 and 48 hours. Data are presented as the mean with error bars indicating the SD. Statistical significance was evaluated by a two-way ANOVA (*n* = 3). (B) Representative images of the immunofluorescence of THP-1-derived macrophages infected with Lp02 and Lp02 Δ*sidJ* (MOI of 1) in gentamicin-containing medium for 48 hours. Fixed cells were probed with anti-*Legionella* antibody (red), Phalloidin (green) and DAPI (blue). Scale bar: 50 µm. Arrowheads indicate LCVs. (C) Quantification of the number of LCVs per cell from panel B. Data are presented as the mean with error bars indicating the SD. Statistical significance was evaluated by a Student‘s *t*-test (*n* = 3). (D) Cell viability determined by a resazurin-based assay in A549 cells infected with Lp02 and Lp02 Δ*sidJ* (MOIs: 0.37, 1.1, 3.3, 10, 30) in gentamicin-containing medium. Data are presented as the mean with error bars indicating the SD. Statistical significance was evaluated by a two-way ANOVA (*n* = 3). (E) Kaplan-Meier survival plot of *Galleria mellonella* larvae infected with the following strains: Lp02 (pZL507), Lp02 Δ*sidJ* (pZL507) and secretion-deficient Lp03 (pZL507) (*n* = 4, 10 larvae per strain). (F) Model for the role of SidJ in *L. pneumophila* intracellular proliferation and virulence (created with Biorender).

These experiments provide evidence that SidJ is required for full proliferation of *L. pneumophila* within the host cells tested and, consequently, for its virulence (**Fig. 1F**). Therefore, we conclude that SidJ is a suitable candidate for exploring a targeted therapeutic approach.

### The host ubiquitin-proteasome system degrades SidJ when expressed in host cells

Previous studies suggested that SidJ homeostasis in the host cytoplasm during infection is regulated by both its secretion through the defective in organelle trafficking /intracellular multiplication type IV secretion system (Dot/Icm T4SS) as well as the degradation by the host proteasome^11^. We therefore investigated in greater detail how SidJ degradation is regulated within host cells. We identified proteins in proximity to transiently overexpressed ultraID-SidJ in HEK293T cells using proximity proteomics^25^ (**Fig. 2A**). In addition to previously reported SidJ interactors (CALM1, RPL13, YWHAZ)^15^, we identified many components of the UPS: ubiquitin (UBB), E1 ubiquitin-activating enzyme (UBA1), E2 ubiquitin-conjugating enzyme (UBE2Q1), three E3 ligases (HUWE1, UBR4, ZNF598) and several proteasome subunits (PSMA4, PSMC2, PSMC5, PSMD6, PSMD11). This list of proteins suggested that the UPS plays an active role in SidJ degradation. Indeed, upon overexpression of haemagglutinin (HA)-tagged SidJ in HEK293T cells, Torin 1 treatment, used as a general inducer of both proteasomal and lysosomal degradation^26^, triggered HA-SidJ degradation as monitored by western blotting (WB) (**Fig. 2B**). Torin 1-induced degradation was confirmed with HiBiT-tagged SidJ in an inducible A549 cell line using the HiBiT assay (**Fig. 2C**). Conversely, the proteasome inhibitor MG-132 stabilized HA-SidJ, as assessed both by WB (**Fig. 2B**) and HiBiT assay (**Fig. 2C**). In a cycloheximide (CHX) chase experiment, HA-SidJ transiently transfected into HEK293T was rapidly degraded following inhibition of the translation by CHX treatment, but this degradation was blocked when the cells were co-treated with MG-132 (**Fig. S2A**).

**Figure 2.**
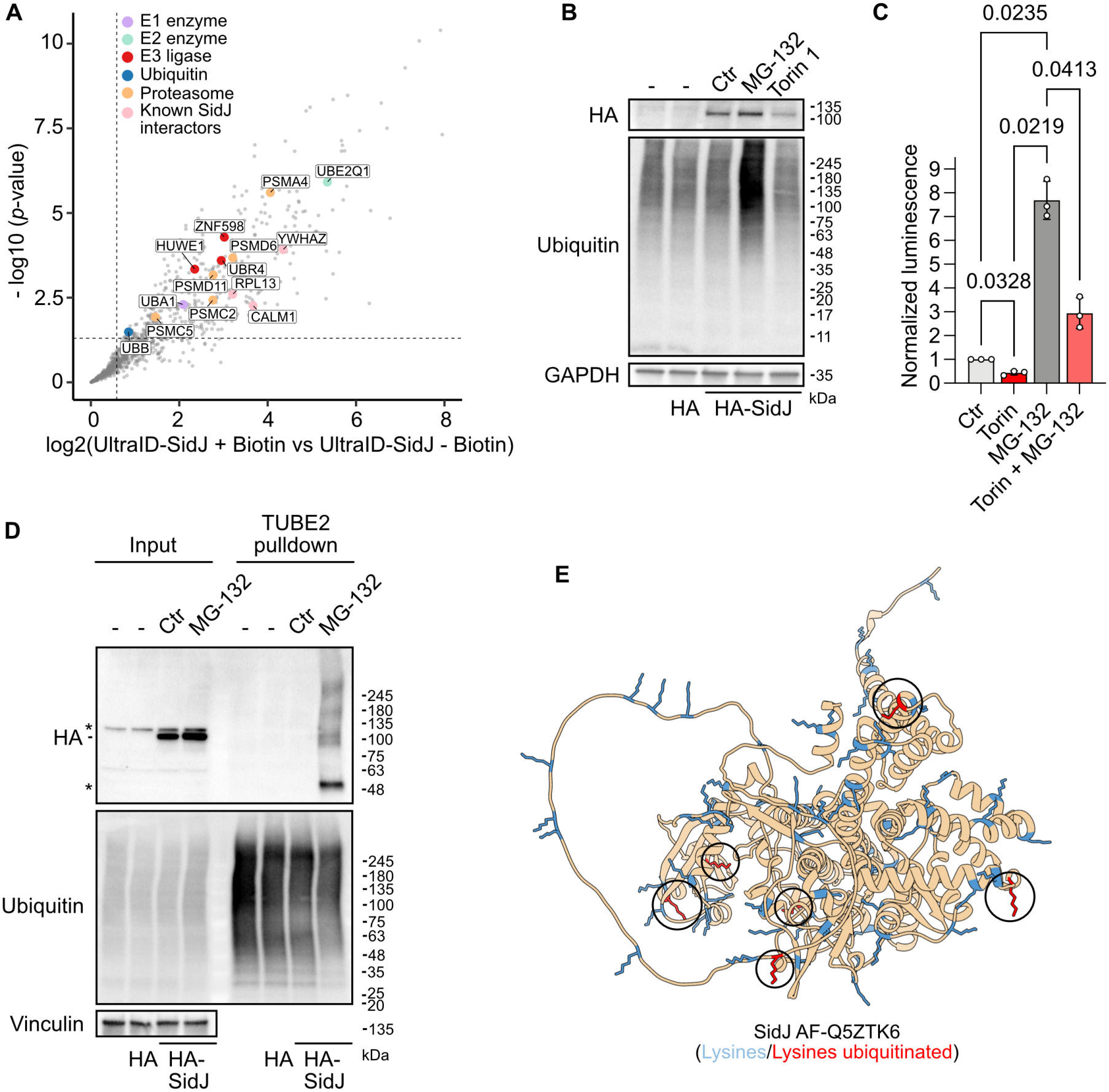
SidJ is degraded by the host ubiquitin-proteasome system upon expression in human cells. (A) Volcano plot showing the identified biotinylated proteins upon ultraID-SidJ overexpression in HEK293T cells and biotin treatment (*n* = 3). (B) WB analysis of lysates from HEK293T cells transiently overexpressing HA-SidJ and treated with DMSO (Ctr), MG-132 (10 µM) or Torin 1 (250 nM) for 6 hours. Membranes were probed with the indicated antibodies. (C) HiBiT assay of doxycycline-inducible stable A549 cells expressing HiBiT-SidJ and treated with DMSO (Ctr), MG-132 (10 µM), Torin 1 (250 nM) or MG-132 (10 µM) + Torin 1 (250 nM) for 6 hours. Data are presented as the mean with error bars indicating the SD. Statistical significance was evaluated by a one-way ANOVA (*n* = 3). (D) WB analysis of the TUBE2 pulldown assay on lysates from HEK293T cells transiently overexpressing HA-SidJ and treated with DMSO (Ctr) or MG-132 (10 µM) for 6 hours. Membranes were probed with the indicated antibodies. * = unspecific signal. (E) AlphaFold prediction of SidJ ternary structure where not ubiquitinated lysines (cyan) and ubiquitinated lysines (red) are highlighted.

We then investigated the ubiquitination of SidJ. Upon inhibition of the proteasome with MG-132, we detected HA-SidJ in the fraction of ubiquitinated proteins enriched using the TUBE 2 pulldown assay (**Fig. 2D**). The smear at high molecular weights suggested that the polyubiquitination of SidJ occurred. To confirm this, we performed an in-cell ubiquitination assay in HEK293T cells transiently transfected with HA-SidJ and Myc-tagged ubiquitin (**Fig. S2B**). We detected HA-SidJ in the fraction of ubiquitinated proteins enriched by Myc pull-down. In addition, HA-SidJ exhibited a shift in the molecular weight and an increase in signal intensity upon MG-132 treatment. To further confirm our findings, we reanalyzed our previously published proteomics data^15^. We identified six ubiquitinated lysines (positions 48, 159, 367, 412, 528 and 816) in this dataset out of the 70 lysines in the SidJ sequence (**Fig. 2E** and **Fig. S2C**).

These data provide evidence that SidJ is ubiquitinated and subsequently degraded by the host proteasome when transiently overexpressed in host cells.

### The dTAG system induces efficient CRBN-mediated degradation of the secreted pool of SidJ

The intrinsic feature of being a target of the UPS has been reported to be predictive of degradability via TPD approaches^27^. Therefore, we used the dTAG system to demonstrate that we could use a PROTAC hijacking the host CRBN, a substrate receptor of CUL4-based E3 ubiquitin ligases, to degrade SidJ^28^. We transiently overexpressed dTAG-2xHA-tagged SidJ (hereafter referred to as dTAG-SidJ) in HEK293T cells and then treated them with serial dilutions of dTAG-13, a commercially available CRBN-based PROTAC developed for the dTAG system^28^. WB analysis showed that dTAG-SidJ was degraded in a concentration-dependent manner with a reduced degradation at high concentrations (**Fig. S3A**), a phenomenon known as the Hook effect previously observed with many PROTACs. A similar trend was observed in HiBiT assays performed in A549, undifferentiated THP-1 and macrophages stable cell lines, in which HiBiT-dTAG-SidJ expression was induced by doxycycline. After 6 hours of dTAG-13 treatment, maximal degradation was cell-line dependent, whereas the Hook effect was a common feature across all the cell lines tested (**Fig. 3A** and **Fig. S3B-C**). Treatment with the negative control dTAG-13-neg did not induce degradation (**Fig. 3A** and **Fig. S3B-C**). To explore the selectivity of this degradation, we performed whole-cell proteomics of HEK293T cells transiently overexpressing dTAG-SidJ treated with dTAG-13 at 0.5 µM for 6 hours. Our data revealed highly selective degradation of SidJ upon dTAG-13 treatment (**Fig. S3D-E**).

**Figure 3.**
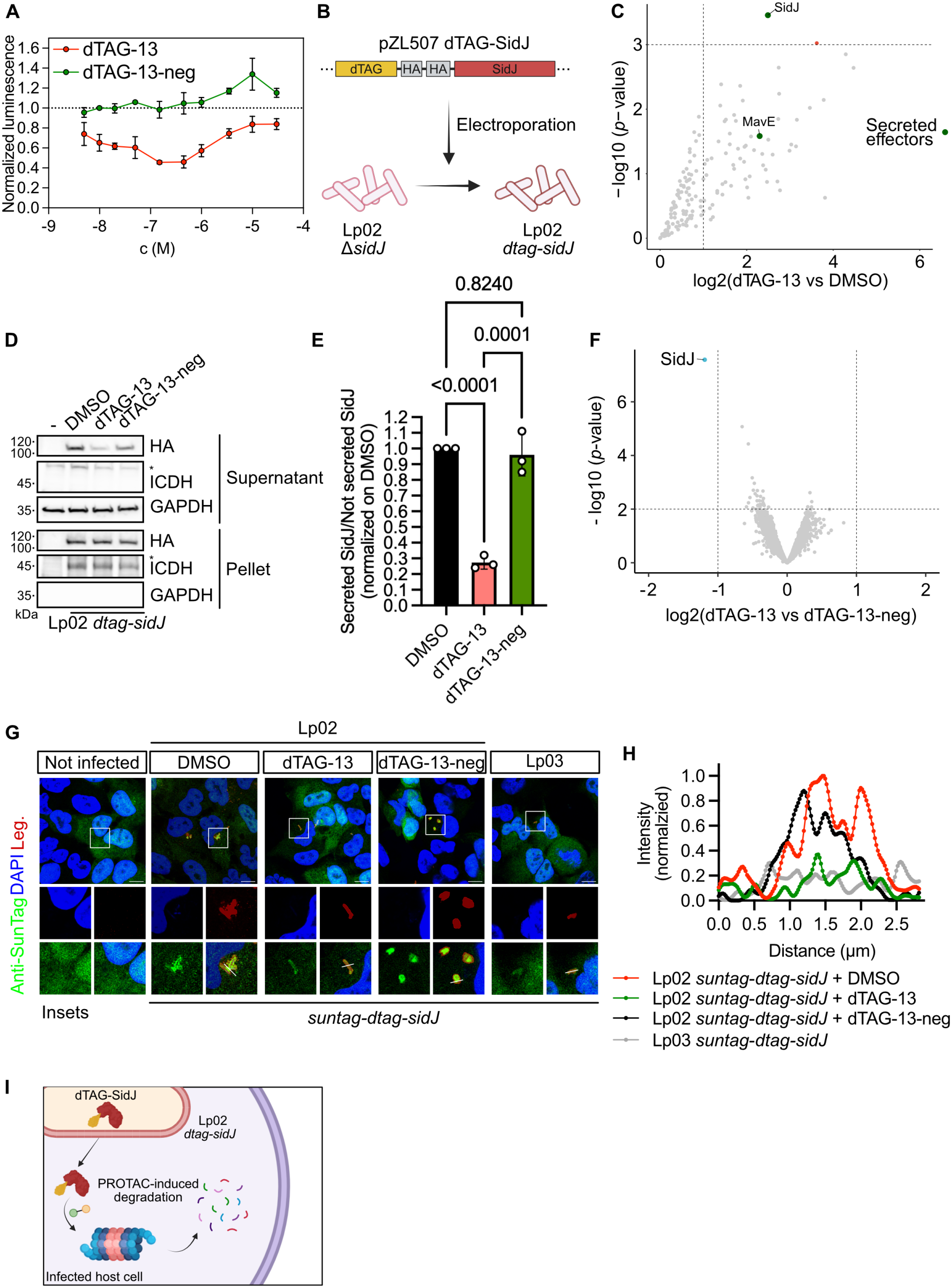
The secreted pool of dTAG-SidJ is degraded by CRBN and the host UPS upon treatment with dTAG-13. (A) HiBiT assay of doxycycline-inducible stable A549 cells expressing HiBiT-dTAG-SidJ treated with dTAG-13 or dTAG-13-neg for 6 hours. Data are presented as the mean with error bars indicating the SD (*n* = 3). (B) Schematic representation of the Lp02 *dtag-sidJ* strain generated by introducing the pZL507-dTAG-SidJ plasmid into the Lp02 Δ*sidJ* strain. (C) Volcano plot for ProxiCapture experiment performed incubating the lysate from Lp02 *dtag-sidJ* with either DMSO or dTAG-13 and purified FLAG-CRBN ΔHBD. Pulldown of the ternary complexes was performed with anti-Flag antibody and analyzed by mass spectrometry (*n* = 3). Effector proteins that are known to be secreted into the host cytoplasm are highlighted in green. Bacterial proteins that are not secreted but passed our threshold are highlighted in red. (D) WB analysis of saponin extraction assay of HEK293T cells transiently overexpressing CD32 and infected with Lp02 *dtag-sidJ* (MOI of 20) and treated with DMSO, dTAG-13 (1 µM) or dTAG-13-neg (1 µM) for 6 hours. Membranes were probed with the indicated antibodies. Supernatant contains the secreted proteins and host cytoplasm; Pellet contains LCVs. * = unspecific signal. (E) Quantification of the saponin extraction assay in panel D. Data are presented as the mean with error bars indicating the SD. Statistical significance was evaluated by a one-way ANOVA (*n* = 3). (F) Volcano plot showing proteomics analysis of the saponin extracted proteins from HEK293T cells transiently overexpressing CD32 and infected with Lp02 *dtag-sidJ* (MOI of 20) and treated with DMSO, dTAG-13 (1 µM) or dTAG-13-neg (1 µM) for 6 hours (*n* = 3). (G) Representative images of the immunofluorescence of A549 SunTag cells infected with Lp02 *suntag-dtag-sidJ* (MOI of 5) and treated with either DMSO, dTAG-13 or dTAG-13-neg 1 µM, or with Lp03 *suntag-dtag-sidJ* (MOI of 5) for 24 hours. Fixed cells were probed with anti-*Legionella* antibody (red) and DAPI (blue). Scale bar: 10 µm. The white line in the crops has been used for the quantification of the anti-SunTag (green) intensity in H. (H) Quantification of the intensity of the anti-SunTag on LCVs from lines in panel G. Intensity was normalized to the maximum value across the four datasets. (I) Schematic representation of the working model of dTAG-SidJ degradation induced by dTAG-13 through the host UPS inside host cytoplasm (created with Biorender).

We then checked whether dTAG-SidJ retained its catalytic activity against SdeA, one of the SidE family proteins targeted by SidJ^14–19^. To do so, we monitored SdeA-mediated ubiquitin ADP-ribosylation on arginine 42 ^29–31^ using the Abcam anti-ubiquitin antibody, which cannot bind ubiquitin that has been modified at that specific arginine residue^29^. Overexpression of dTAG-SidJ in HEK293T cells abolished the GFP-SdeA-mediated ubiquitin modification (**Fig. S4A**). We further confirmed that dTAG-SidJ was catalytically active by monitoring HIF1-alpha expression^29^. GFP-SdeA-induced HIF1-alpha expression was abolished upon co-expression of dTAG-SidJ (**Fig.S4B**).

To induce a dTAG-13-dependent degradation, CRBN must be expressed by infected cells. Our WB data showed that the expression of CRBN in A549 cells was not affected by Lp02 infection (**Fig. S5A-B**). In addition, infected cells had the same levels of ubiquitinated proteins as the uninfected sample (**Fig. S5C-D**), suggesting that the ubiquitination machinery is fully functional upon infection. Moreover, proteasome activity was reported to be essential for *L. pneumophila* proliferation within host cells^32^. Overall, all the components of the UPS needed for CRBN-based TPD are present in *L. pneumophila-*infected human cells.

To test whether this degradation could also be achieved in human cells infected with *L. pneumophila*, we complemented the Lp02 Δ*sidJ* strain with the pZL507 plasmid carrying the fusion construct dTAG-SidJ (hereafter referred to as Lp02 *dtag-sidJ*) (**Fig. 3B**). The dTAG-SidJ protein was expressed by this strain both in bacterial cultures and within host cells after infection (**Fig. S6A-B**). We also confirmed that the protein is translocated into host cytoplasm upon infection of HEK293T cells transiently overexpressing CD32 by performing saponin-based extraction of secreted bacterial proteins^12^ (**Fig. S6C**).

To investigate the formation of a ternary complex between CRBN and dTAG-SidJ and assess its selectivity with respect to the bacterial proteome, we used a chemoproteomics approach in which a recombinantly purified N-terminally FLAG-tagged CRBN ΔHBD (hereafter called FLAG-CRBN ΔHBD) was used to enrich ternary complexes that were subsequently characterized by mass spectrometry (ProxiCapture)^33,34^. We incubated the lysate of Lp02 *dtag-sidJ* with dTAG-13 and FLAG-CRBN ΔHBD and determined its interactome after co-immunoprecipitation. Among the more than 330 effectors secreted by *L. pneumophila* that could potentially be recruited to CRBN, dTAG-SidJ was the top interactor in our dataset (**Fig. 3C**). We identified only one additional secreted effector recruited to CRBN, MavE. These results demonstrated the high selectivity of the dTAG system even in the context of the *L. pneumophila* proteome.

We then assessed degradation of dTAG-SidJ in infected cells. We infected A549 cells with Lp02 *dtag-sidJ* and then treated them with serial dilutions of dTAG-13 for 48 hours. WB analysis of these samples showed that dTAG-SidJ was degraded in infected cells in a concentration-dependent manner (**Fig. S6D-E**). We confirmed this degradation in macrophages infected with Lp02 *dtag-sidJ* and treated with dTAG-13 for 24 and 48 hours (**Fig. S6F**). To verify that this degradation affected the secreted pool of dTAG-SidJ, we performed saponin extraction of LCVs from HEK293T cells transiently overexpressing CD32 that had been infected with Lp02 *dtag-sidJ* and treated with dTAG-13 for 6 hours. WB analysis revealed that the secreted fraction (supernatant) of dTAG-SidJ was degraded upon dTAG-13 treatment but not upon dTAG-13-neg treatment (**Fig. 3D-E**). The amount of intrabacterial dTAG-SidJ (pellet) was not affected by the treatment (**Fig. 3D**). The degradation induced by dTAG-13 was reversed when cells were co-treated with MG-132, indicating that this process depended on proteasomal activity (**Fig. S6G-H**). To determine the selectivity of degradation in cells infected with Lp02 *dtag-sidJ*, the saponin-extracted fraction was processed for mass spectrometry 6 hours after treatment with DMSO, dTAG-13 or dTAG-13-neg. The comparison of uninfected cells with cells infected with Lp02 *dtag-sidJ* identified SidJ as the top enriched protein further confirming its secretion into the host cytoplasm (**Fig. S6I**). We did not identify any other bacterial effector in this dataset. We speculate that this reflects a technical limitation due to the low expression and secretion levels of endogenously expressed effectors. When comparing dTAG-13-treated sample with the negative control dTAG-13-neg, we observed a statistically significant and highly selective degradation of SidJ, indicating that this degradation was dependent on CRBN binding (**Fig. 3F**). Calmodulin, which forms a complex with SidJ, was not significantly modulated across the reported conditions. We further demonstrated the degradation of the secreted fraction of dTAG-SidJ in infected cells using the SunTag system^35^. This system involves generating a strain expressing a bacterial effector fused to 24 repeats of a GCN4 peptide (SunTag) and a host cell line expressing a single-chain variable fragment antibody against GCN4 fused to a fluorescent protein (anti-SunTag). Upon secretion of the effector into host cytoplasm, the anti-SunTag binds the SunTag-tagged effector leading to signal amplification at sites of the effector localization^36,37^. We then generated Lp02 and Lp03 strains expressing SunTag-dTAG-SidJ and infected A549 cells stably expressing anti-SunTag to visualize the secreted fraction of SidJ. In cells infected with Lp02 *suntag-dtag-sidJ*, 6 hours after treatment the LCVs were anti-SunTag positive, indicating the secretion of SunTag-dTAG-SidJ and its recruitment back to the LCV (**Fig. 3G-H** and **S6J**). Upon treatment with dTAG-13, the intensity of the anti-SunTag signal on the LCV decreased, confirming the degradation of the secreted pool of this protein (**Fig. 3G-H** and **S6J**). The intensity of the anti-SunTag signal on the LCV after treatment with dTAG-13-neg was comparable to that in the DMSO-treated samples, further demonstrating that the degradation was CRBN-dependent (**Fig. 3G-H** and **S6J**). When cells were infected with the negative control Lp03 *suntag-dtag-sidJ* strain, the intensity of the anti-SunTag signal on the LCV decreased markedly (**Fig. 3G-H** and **S6J**).

Overall, our data demonstrate that translocated, dTAG-tagged SidJ can be selectively depleted by a CRBN-recruiting PROTAC through the host UPS, without affecting its intrabacterial pool (**Fig. 3I**).

### Degradation of dTAG-SidJ translocated in host cells decreases bacterial proliferation and virulence

We aimed to understand the effect of dTAG-SidJ degradation on bacterial proliferation within host cells. Therefore, we infected macrophages with Lp02 *dtag-sidJ* and treated them with serial dilutions of dTAG-13 in gentamicin-containing medium to kill extracellular bacteria 1 hour after infection. After 48 hours, we determined the number of LCVs by IF and observed a statistically significant decrease in the number of LCVs at the two highest concentrations of dTAG-13 (**Fig. 4A-B**). These results correlated with the degradation data which showed the maximal degradation at 1 µM (**Fig. S6D-E**). To further confirm our findings, we infected A549 cells with Lp02 *dtag-sidJ* or Lp03 (as a negative control) and treated them in presence or absence of dTAG-13 for 24 hours. The samples were stained for calnexin, an ER marker recruited to the LCVs, and with an anti-*Legionella* antibody. In the vehicle-treated sample, the number of calnexin-positive LCVs was higher than in cells infected with the negative control Lp03 (**Fig. 4C-D**). The number of calnexin-positive LCVs decreased upon dTAG-13 treatment, confirming that PROTAC-induced SidJ degradation decreases the intracellular proliferation of the Lp02 *dtag-sidJ* strain (**Fig. 4C-D**).

**Figure 4.**
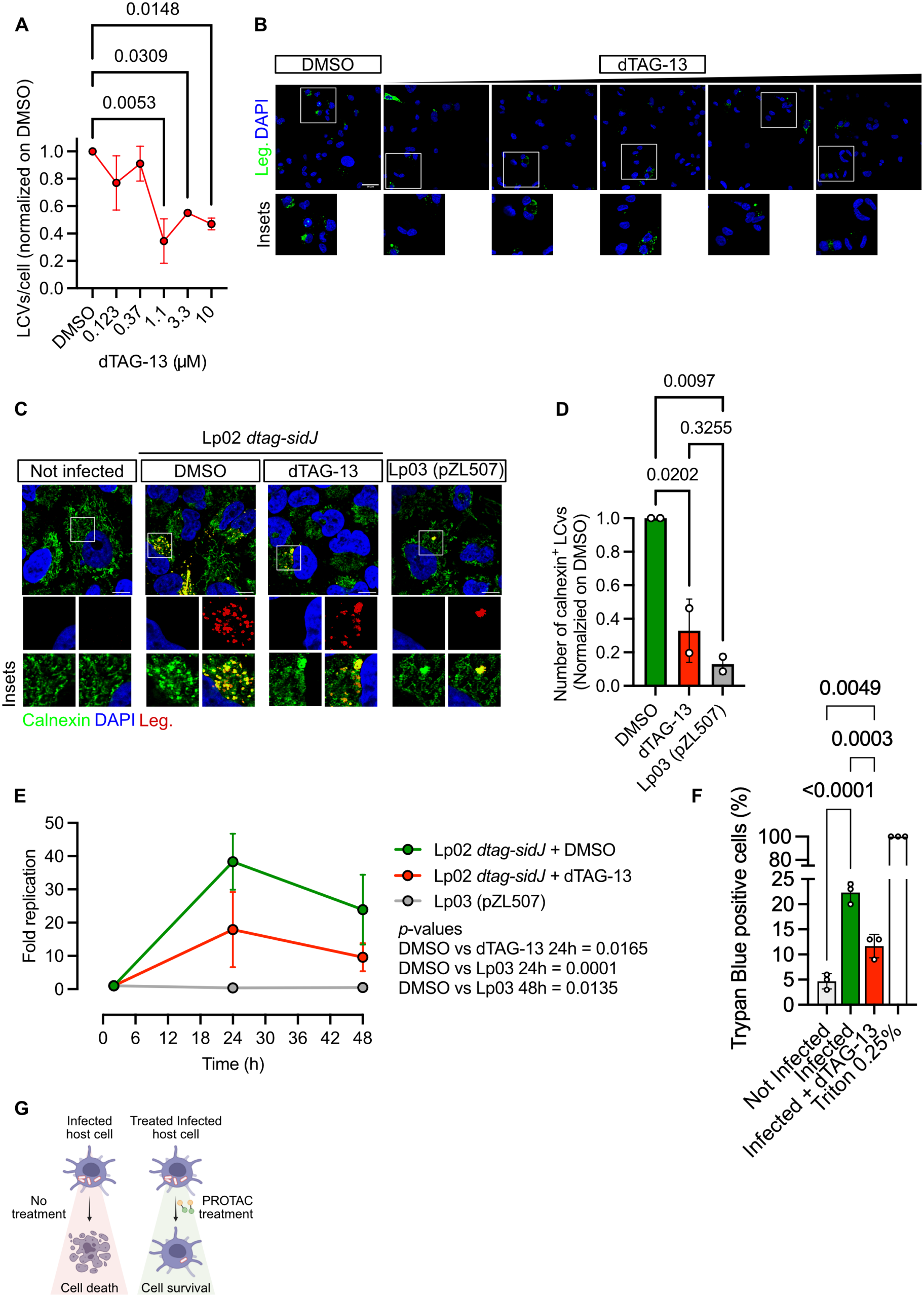
PROTAC-induced degradation of dTAG-SidJ in the host cytoplasm impairs bacterial intracellular proliferation and virulence. (A) Quantification of the number of LCVs per cell from panel B. Data are presented as the mean with error bars indicating the SD. Statistical significance was evaluated by a one-way ANOVA (*n* = 2). (B) Representative immunofluorescence images of THP-1-derived macrophages infected with Lp02 *dtag-sidJ* (MOI of 0.5) in gentamicin-containing medium and treated with serial dilutions of dTAG-13 (0.12, 0.37, 1.1, 3.3 or 10 µM) or DMSO for 48 hours. Fixed cells were probed with anti-*Legionella* antibody (red) and DAPI (blue). Scale bar: 50 µm. (C) Representative immunofluorescence images of A549 cells infected with Lp02 *dtag-sidJ* (MOI of 5) and treated with either DMSO or dTAG-13 (1 µM), or infected with Lp03 (pZL507) for 24 hours. Fixed cells were probed with anti-*Legionella* (red) and anti-calnexin (green) antibodies and DAPI (blue). Scale bar: 10 µm. (D) Quantification of the number of LCVs per cell from panel C. Number of cells: DMSO = 648; dTAG-13 (1 µM) = 657; Lp03 (pZL507) = 639. Data are presented as the mean with error bars indicating the SD. Statistical significance was evaluated by a one-way ANOVA (*n* = 2). (E) CFU assay performed at 2, 24 and 48 hours on A549 infected with MOI of 1 of Lp02 *dtag-sidJ* (*n* = 3) or Lp03 (pZL507) (*n* = 2) in gentamicin-containing medium treated with either DMSO or dTAG-13 (1 µM). Data are presented as the mean with error bars indicating the SD. Statistical significance was evaluated by a two-way ANOVA. (F) Trypan Blue exclusion assay of A549 uninfected or infected with *dtag-sidJ* (MOI of 10) and treated with DMSO or dTAG-13 (1 µM). Triton X-100 (0.25%) was used as positive control. Data are presented as the mean with error bars indicating the SD. Statistical significance was evaluated by a one-way ANOVA (*n* = 3). (G) Schematic model illustrating the effects of PROTAC-induced dTAG-SidJ degradation on intracellular bacterial proliferation and virulence in cells infected with Lp02 *dtag-sidJ* (created with Biorender).

To confirm the IF data, we performed a CFU assay in A549 cells infected with Lp02 *dtag-sidJ* and treated the cells with dTAG-13 in gentamicin-containing medium 1 hour after infection. We collected samples every 24 hours for 2 days and performed the CFU assay to determine intracellular bacterial proliferation. dTAG-13 treatment significantly decreased bacterial proliferation compared with the control sample at both 24 and 48 hours (**Fig. 4E**). The negative control strain Lp03 (pZL507) failed to replicate within A549 cells (**Fig. 4E**).

We therefore asked whether the reduction in proliferation upon dTAG-13 treatment also affected the virulence of the strain. To this end, we repeated the infection experiment and assessed cell viability after 24 hours of dTAG-13 treatment using Trypan Blue staining. Infection of A549 cells with Lp02 *dtag-sidJ* increased the percentage of Trypan Blue-positive cells compared with uninfected cells, indicating increased host cell death (**Fig. 4F**). When infected cells were treated with dTAG-13, the percentage of Trypan Blue-positive cells decreased, suggesting a partial rescue of the cell death phenotype upon dTAG-SidJ degradation and, consequently, reduced virulence (**Fig. 4F**).

We then investigated if we could apply PROTACs to degrade SidJ in the natural hosts of *L. pneumophila*. We first searched for CRBN orthologs in *A. castellanii* and *Dictyostelium discoideum* using protein basic local alignment search tool (BLASTp). The initial BLASTp results yielded low-scoring hits with sequence identities below 40% and E-values above 0.01 (**Fig. S7A-B**). We further validated these results using a MSA MAFFT alignment to the human CRBN sequence with the top two hits from the BLASTp search, Gem-associated protein 2 from *D. discoideum* and zinc finger C3HC4-type domain-containing protein from *A. castellanii*. The alignment revealed poor sequence conservation with a very low number of conserved amino acids across the three proteins (**Fig. S7C**). Reciprocal BLASTp queries of the top hits from both natural hosts against the human proteome resulted in different human candidate orthologs. Human CRBN was not among the top 100 reciprocal hits for either species. These findings suggest that CRBN-based PROTACs would not be suitable for use in in these two natural hosts of *L. pneumophila*.

These data show that PROTAC-mediated degradation of dTAG-SidJ by the host UPS decreases intracellular proliferation of the Lp02 *dtag-sidJ* strain and reduces infection-induced host cell death (**Fig. 4G**).

### Degradation of dTAG-SidJ produces an immunogenic bacterial peptide presented by HLA-A molecules

Given the dTAG-13-mediated degradation of SidJ, it is likely that SidJ-derived peptides are generated and that they could bind major histocompatibility complex (MHC) class I /human leukocyte antigen class I (HLA-A) molecules. To predict the likelihood of presentation of SidJ-derived peptides, we used netMHCpan^38^. Several SidJ-derived peptides were predicted to bind both HLA-A alleles 02:01 (**Fig. S8A**) and 24:02 (**Fig. S8B**), two of the most abundant HLA-A alleles in the human population^39^. We then performed qualitative immunopeptidomics of THP-1 HiBiT-dTAG-SidJ cells treated with or without dTAG-13 for 6 hours to investigate whether PROTAC treatment affects the binding of SidJ-derived peptides to HLA-A molecules. We identified one SidJ-derived peptide (TLIEGTMQL) in both conditions (**Fig. 5B**) that was also predicted by netMHCpan to be a strong binder (**Fig. S8A**). Most peptides were assigned to HLA-A*02:01 (**Fig. S8C-E**). The peptides identified as binders showed a typical length distribution for MHC class I peptides (**Fig. S8F**). The binding of the TLIEGTMQL peptide to HLA was enhanced in the dTAG-13-treated cells compared to the DMSO treated condition (**Fig. 5B**), suggesting that PROTAC mediated degradation increases HLA presentation of SidJ-derived peptides.

**Figure 5.**
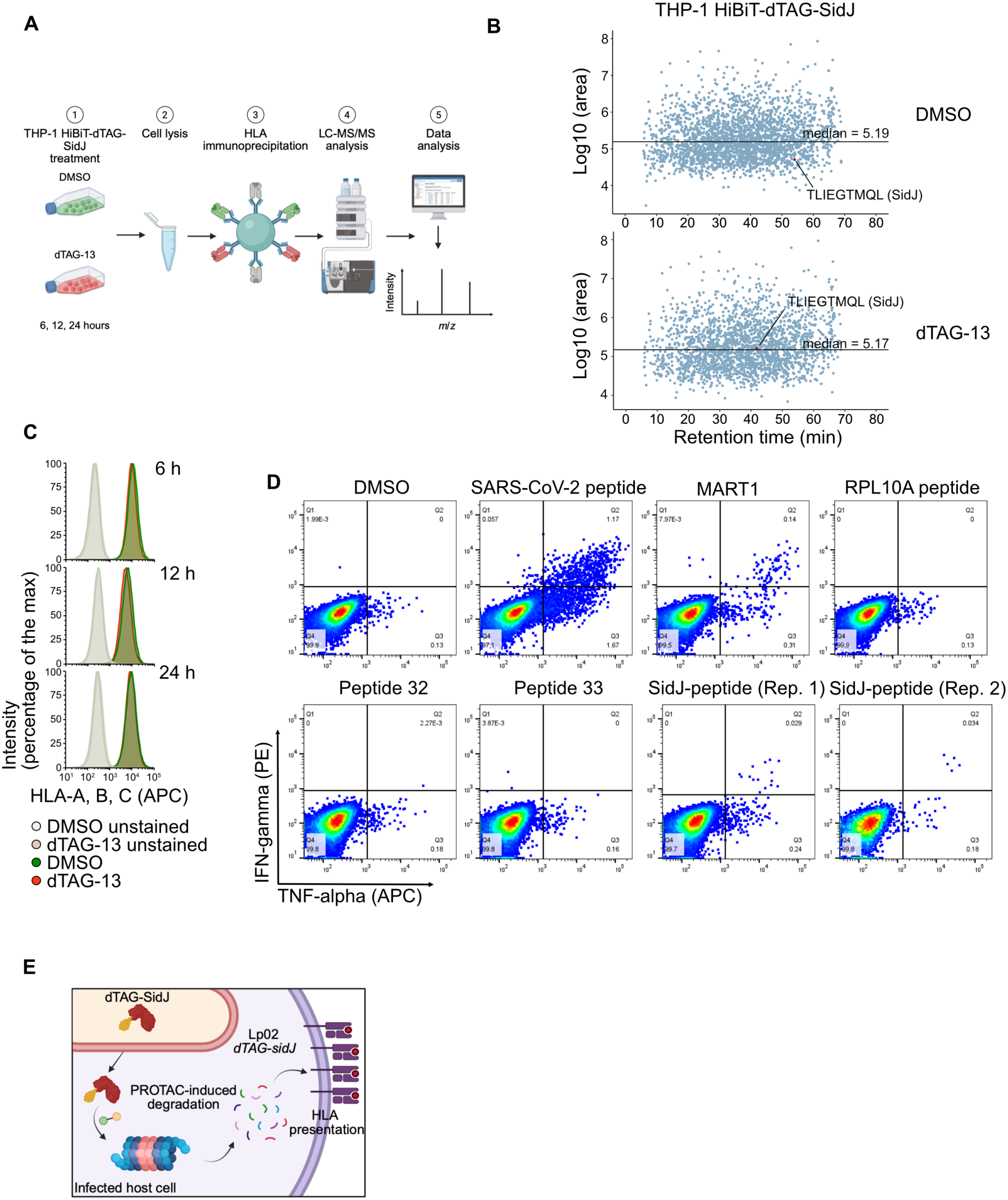
PROTAC-induced degradation resulted in MHC class I presentation of an immunogenic SidJ-derived peptide. (A) Depiction of the experimental workflow for qualitative immunopeptidomics experiment performed. Doxycycline-inducible stable THP-1 cells expressing HiBiT-dTAG-SidJ cells were treated with either DMSO or 150 nM dTAG-13 for 6 hours. (B) Results of the qualitative immunopeptidomics. The integral of the intensity of the identified unique peptides is plotted versus the retention time. TLIEGTMQL is the only SidJ-derived peptide identified. (C) Flow cytometry analysis of total HLA-A, B, C (APC) exposure on the surface of doxycycline-inducible stable THP-1 cells expressing HiBiT-dTAG-SidJ treated with either DMSO or 450 nM dTAG-13 for 6, 12 and 24 hours. Unstained samples were used as controls. See Fig. S10A for the gating strategy. (D) Flow cytometry analysis of the *in vitro* T cell priming assay. After co-culture with peptide pulsed autologous dendritic cells, CD3^+^ CD8^+^ T cells from a healthy HLA-A*02:01^+^ donor were either not re-stimulated (DMSO) or re-stimulated with the following peptides: SARS-CoV-2 or MART1 (positive controls); RPL10A, peptides 32 or 33 (negative controls); SidJ peptide TLIEGTMQL (in duplicate). The cells were stained for intracellular IFN-gamma (PE) and TNF-alpha (APC). See Fig. S9B for the gating strategy and Fig. S9C for the PMA + ionomycin positive control. (E) Schematic model of the hypothetical mechanism taking place in infected cells: upon PROTAC-induced degradation, SidJ-derived immunogenic peptides are presented by HLA-A molecules (created with Biorender).

To ensure that HLA exposure on the cell surface was not affected by PROTAC treatment, we assessed HLA levels on the plasma membrane using flow cytometry at 6, 12 and 24 hours after treatment (**Fig. S9A**). Treatment with dTAG-13 did not result in any difference in the abundance of HLA on the surface of THP-1 HiBiT-dTAG-SidJ cells compared with the DMSO treatment at any time point (**Fig. 5C**).

To determine the immunogenic potential of the SidJ peptide detected at higher intensity in the HLA-A*02:01 immunopeptidome of the THP-1 HiBiT-dTAG-SidJ cells treated with dTAG-13 compared to the DMSO control, we performed an *in vitro* T cell priming assay with peripheral blood mononuclear cells (PBMCs) from healthy HLA-A*02:01-positive donors. Peptide-pulsed monocyte-derived dendritic cells were co-cultured with autologous CD3^+^ CD8^+^ T cells, followed by peptide restimulation and intracellular cytokine staining for IFN-gamma and TNF-alpha. Treatment with PMA and ionomycin as positive control induced peptide- and T cell receptor-independent T cell activation (33.7%, **Fig. S9C**). The SidJ-derived peptide TLIEGTMQL elicited a robust CD3^+^ CD8^+^ T cell response, as evidenced by a markedly higher fraction of double-positive IFN-gamma and TNF-alpha-producing CD3^+^ CD8^+^ T cells upon restimulation compared with DMSO and RPL10A negative controls (**Fig. 5D**). The response also exceeded those observed with other HLA-A*02:01-restricted peptides 32 and 33 (**Fig. 5D**). The magnitude of the SidJ-specific T cell response (0.029% and 0.034%) was lower than those elicited by the SARS-CoV-2 and MART1 positive controls (1.17% and 0.14%, respectively, **Fig. 5D**). MART1- and SARS-CoV-2-specific responses are likely to include pre-existing memory T cell populations, whereas priming against the SidJ peptide most likely reflects the *de novo* activation of naive T cells. Thus, the lower absolute frequency of SidJ-reactive cells does not preclude physiological relevance, but is instead consistent with the expected magnitude of a primary, antigen-naive CD8^+^ T cell response. Collectively, the SidJ-derived peptide elicited a clearly detectable CD8^+^ T cell response that substantially exceeded the responses observed with DMSO and RPL10A negative controls as well as with the other HLA-A*02:01*-*restricted peptide 32 and peptide 33 (**Fig. 5D**).

Together, these data show that PROTAC-mediated degradation of dTAG-SidJ expressed in human cells results in the MHC class I presentation of a SidJ-derived peptide with the capacity to prime peptide-specific and proinflammatory CD8^+^ T cell responses *in vitro* (**Fig. 5E**).

## Discussion

Bacterial secretion systems enable pathogens to manipulate host cells, but they also expose bacterial proteins to the host degradation machinery. In this study, we exploit this vulnerability by inducing the proteasomal degradation of a translocated bacterial metaeffector. Using *L. pneumophila* as a model intracellular pathogen, we establish SidJ as a determinant of optimal intracellular proliferation and virulence and show that SidJ expressed in human cells is susceptible to ubiquitin-dependent proteasomal degradation. The dTAG system enabled us to harness endogenous CRBN to selectively degrade the translocated pool of tagged SidJ during infection, leaving its intrabacterial pool unaffected. This approach restricted intracellular proliferation and reduced infection-induced host cell death. In parallel, degradation of SidJ expressed in human cells promoted the presentation of a SidJ-derived HLA class I peptide with immunogenic potential. These findings establish a proof of concept for exploiting host protein degradation to disarm intracellular pathogens and suggest a potential link between effector degradation and adaptive immunity.

Recently, an auxin-inducible degradation system was developed to induce the degradation of bacterial effectors within host cells during infection through the transiently overexpressed E3 ligase SCF-OsTIR1(F74G). This system was applied to investigate the function of the *Chlamydia trachomatis* effectors Cdu1 and IncA, which localize to inclusion membranes^40^. Our study extends this concept beyond the investigation of effector function by exploiting an endogenous human E3 ligase substrate receptor, CRBN, to selectively deplete a translocated metaeffector during infection. The resulting restriction of intracellular bacterial proliferation and reduction in host cell death demonstrate the biological relevance of targeted degradation at the host-pathogen interface.

An important implication of this strategy is that targeting a translocated effector may circumvent a major barrier to the development of antimicrobial agents against Gram-negative bacteria: penetration of the bacterial envelope^1^. Rather than entering the bacterium, the degrader acts on a bacterial protein that has become accessible in the host cytoplasm. Whether this principle extends to other pathogens remains to be established. SidJ itself is not conserved in other clinically relevant bacteria, limiting the potential application of SidJ-selective degraders to *L. pneumophila*^16^. Thus, effector-targeting degraders could represent pathogen-specific compounds. Their potential use in combination with conventional antibiotics is an attractive avenue for future investigation^1,41,42^. In the case of *L. pneumophila*, levofloxacin and azithromycin are examples of clinically used antibiotics^43,44^.

The high degree of functional redundancy in the repertoire of secreted effectors suggests that target validation is a critical first step in the development of this type of antibacterial PROTACs. In *L. pneumophila* only four Dot/Icm T4SS substrates out of approximately 330 have been reported to cause proliferation defects within both human macrophages and different species of amoebae upon deletion. For other effectors, including SidJ, the proliferation defect phenotype varies across different host cells^45^.

The dTAG experiments establish the feasibility of targeting a translocated effector using the host UPS, but they do not establish pharmacological degradation of native SidJ. Therefore, the development of SidJ-selective PROTACs remains an important next step. CRBN-mediated degradation was substantial but incomplete in both transient expression and infection experiments. Therefore, a rational choice of the most suitable E3 ligases for degradation in alveolar macrophages may increase maximal degradation and, consequently, the antimicrobial effect^46,47^.

Beyond the advantages of event-driven pharmacological mechanism of degraders^48^, the use of host proteasomal degradation to target bacterial proteins raises an intriguing question: can this approach also enhance the presentation of microbial antigens? Previous studies have shown that JQ1-based PROTACs can induce MHC class I presentation of peptides derived from BET proteins, suggesting a potential role for PROTACs in immunotherapy^49^. Similarly, dTAG-7-induced degradation of the fusion protein GFP-SIINFEKL-dTAG increased MHC class I presentation of the SIINFEKL peptide^50^. In human cells expressing dTAG-SidJ, we detected by immunopeptidomics a SidJ-derived HLA class I peptide (TLIEGTMQL) in both control and degrader-treated conditions, with a higher signal following degrader treatment. The HLA-A*02:01-restricted SidJ epitope TLIEGTMQL was able to prime functional, proinflammatory CD8⁺ T cell responses *in vitro* when presented by peptide-pulsed antigen-presenting cells. These observations link induced degradation of a bacterial protein with antigen presentation and establish the immunogenic potential of the identified epitope. They do not yet demonstrate enhanced T cell recognition of infected cells.

Taken together, our findings suggest a potential dual mechanism of action: restriction of intracellular bacterial proliferation by selective degradation of a virulence-associated metaeffector, coupled with the possibility of promoting the presentation of metaeffector-derived antigens to CD8⁺ T cells. It has been reported that, in host cells infected at high MOI with *L. pneumophila*, the plasma membrane pool of MHC class I molecules decreases and stimulation of allogeneic PBMCs is severely impaired, suggesting a possible defect in antigen presentation to CD8^+^ T cells^51^. However, it has been demonstrated that depletion of CD8^+^ T cells increases bacterial load and mortality upon *L. pneumophila* infection^52^. Furthermore, animals infected with or vaccinated against *L. pneumophila* developed a protective specific immunity and patients who recovered from Legionnaires’ disease developed a *L. pneumophila*-specific adaptive immune response^53–57^. It has also been demonstrated that protective immunity against *L. pneumophila* requires both T cells and B cells^58–60^. Whether degrader-induced effector depletion enhances protective immunity during infection remains to be established.

The concept of using TPD to stimulate an immune response against a pathogen has also been applied for the development of influenza vaccines. Fusion of influenza viral proteins with proteasome-targeting degrons generated infectious viruses that, upon infection of host cells, were live attenuated by their degradation by the host proteasome^61^. These vaccines elicited robust and broad humoral, mucosal and cellular immunity, including an antigen-specific T cell immune response^62,63^.

In conclusion, our study reveals an opportunity to turn the bacterial delivery of virulence factors into a vulnerability: once translocated into host cells, these proteins can be targeted by the host degradation machinery. The potential to couple restriction of intracellular infection with the presentation of microbial antigens provides a rationale for exploring effector-targeted protein degradation as an antimicrobial modality.

### Limitations of the study

Our study has limitations that will need to be addressed in future investigations. The experiments performed on SidJ were based using overexpression systems, including transient overexpression in human cells and inducible overexpression in Lp02 *dtag-sidJ*. Endogenous tagging in *L. pneumophila* will enable the use of inducible degrons to better study the degradability of different effector proteins under more physiologial conditions.

Upon dTAG-13 treatment, SidJ was not fully degraded, and intracellular bacterial proliferation was not completely impaired. One possible explanation may be that dTAG-SidJ is continuously secreted from the bacterial cytoplasmic pool, thereby replenishing the secreted pool and challenging the effectiveness of PROTAC-mediated degradation. This could be due to the IPTG-inducible strain used in this study, or it could be an inherent limitation of this approach. Another possible explanation could be that CRBN is not the most suited E3 ligase for SidJ degradation in the cell lines used in this study. The development of a SidJ-selective PROTAC is needed to further validate the model presented in this manuscript and potentially address these limitations.

The antigen presentation experiments relied on cells expressing dTAG-SidJ, while T cell responses were assessed using peptide-pulsed antigen-presenting cells. Further studies will be required to determine whether targeted effector degradation enhances immune recognition of infected cells and contributes to protective immunity.

## Materials and Methods

### Cell culture

Cell lines were cultured in a 5% CO_2_ humidified atmosphere at 37 °C. HEK293T (American Type Culture Collection, ATCC) cells and A549 (ATCC) cells were culture in Dulbecco’s modified Eagle’s medium (DMEM, Gibco) supplemented with 10% heat-inactivated fetal bovine serum (FBS, Gibco) and 5% penicillin-streptomycin (Thermo Fisher Scientific). THP-1 (a gift from Stefan Knapp, Goethe University Frankfurt) cells were grown in Roswell Park memorial institute (RPMI) 1640 medium (Gibco) supplemented with 10% FBS, 5% penicillin-streptomycin, 1% MEM non-essential amino acids solution (Gibco) and 1% sodium pyruvate (Thermo Fisher Scientific). THP-1 differentiation into macrophages was induced with 200 nM phorbol 12-myristate-13-acetate (PMA, Sigma-Aldrich) for 3 days and refreshed with media without PMA for one more day if needed. To generate stable inducible cell lines, HEK293T were co-transfected with pCWK-HiBiT-dTAG-SidJ, pCWK-HiBiT-SidJ or pHR-scFv-GCN4-mStayGold-GB1-dWPRE (1.1 µg), pPAX2 (2.7 µg) and pMD2.G (1 µg) using Turbofect reagent (Thermo Fisher Scientific). After 2 days, the lentivirus containing media was collected, centrifuged to remove dead cells and stored at -80 °C. THP-1 or A549 cells were seeded and after 24 hours were infected with lentivirus-containing media supplemented with 8 µg/mL polybrene (Merck). The day after the media was replaced with fresh media containing 2 µg/mL puromycin (Invivogen) for A549 cells and 0.5-1 µg/mL puromycin for THP-1 cells. All the inducible cell lines were constantly kept in culture with antibiotics. The cell lines were subcultured and grown to sub confluence before each experiment. In transient expression experiments, cell lines were transfected with GeneJuice (Merck). All the cell lines were regularly tested for mycoplasma contamination using quantitative polymerase chain reaction (qPCR).

The cell lines were treated with different compounds as indicated in the different experiment. For the transient overexpression experiments and HiBiT experiments on the THP-1 HiBiT-SidJ, the cells were treated with 10 µM MG-132 (Selleckhem), 250 nM Torin 1 (Tocris) and/or 200 µM cycloheximide (Merck) for 6 hours. dTAG-13 (Tocris) and dTAG-13-neg (Tocris) were used at different concentrations for 6 hours to treat THP-1 HiBiT-dTAG-SidJ and A549 HiBiT-dTAG-SidJ. For experiments with infected cells, A549 or THP-1 derived macrophages were treated with 1 µM dTAG-13 (Tocris) for either 2, 24 or 48 hours. Doxycycline (Takara Bio) at 1 µg/mL was used to induced expression of the protein of interest in the stable inducible cell lines. In all the experiments, the control samples were treated with DMSO (Carl Roth) to match the percentage of DMSO in the treated samples.

### Legionella pneumophila strains, cultures and infections

*L. pneumophila* Lp02, Lp02 Δ*sidJ*, Lp02 (pZL507), Lp02 Δ*sidJ* (pZL507), Lp03 (pZL507), Lp02 *dtag-suntag-sidJ*, Lp03 *dtag-suntag-sidJ* strains used in this study were derivatives of the Philadephia 1 strains Lp02 and Lp03^64^. The Lp02 *dtag-sidJ* strain was produced by complementing the Lp02 Δ*sidJ* strain with pZL507-dTAG-HA-HA-SidJ plasmid as previously described^65^. All the strains were grown as previously described^15,66^. Briefly, the strains were grown on N-(2-Acetamido)-2-aminoethanesulfonic acid (ACES) charcoal yeast extract (CYE) agar plates for 3 days and then inoculated in 3 mL of ACES buffered yeast extract (AYE) liquid medium at optical density at 600 nm (OD600) of 0.3 for 16-21 hours at 37 °C and 215 rounds per minutes (rpm). The Lp02 *dtag-sidJ* strain was induced with 200 µM isopropyl β-D-1-thiogalactopyranoside (IPTG, Santa Cruz Biotechnology) for at least 4-6 hours before infection. All the infections were performed with inoculums having an OD600 of 2.5-3.8 that corresponds to the late exponential/post exponential phase.

In all the infections experiments, A549 or THP-1-derived macrophages were seeded and treated in supplemented DMEM or RMPI 1640 without penicillin/streptomycin, respectively. The cells were infected with the multiplicity of infection (MOI) indicated in the different experiments and centrifuged at 500 x *g* for 10 minutes at room temperature (RT) to synchronize the infection. In all the experiments, 1 hour after the infection, the media was replaced with fresh media supplemented with 10 µg/mL gentamicin (Gibco) and the indicated compounds. Gentamicin was applied to kill extracellular bacteria and focus on intracellular proliferation^67^.

### Saponin extraction of translocated bacterial proteins

Protein secreted by *L. pneumophila* were extracted as previously described^12^. HEK293T cells were transiently transfected with CD32 and were infected with an MOI of 20 with Lp02 *dtag-sidJ* and uninfected cells were used as a control. After 1 hour 10 µg/mL gentamicin was added to the media. Six hours after infection the cells were washed twice with ice cold Dulbecco’s phosphate-buffered saline (DPBS) and collected in 300 µL of ice cold 0.2% saponin (Merck). The samples were incubated 30 minutes on ice and vortexed every 5 minutes. Lysates were centrifuged at 8,000 x *g* for 15 minutes at 4 °C. The pellets containing the bacteria were then directly resuspended in Laemmli sample buffer (Bio-Rad) 1X supplemented with 5.5 M urea and 2.5% 2-mercaptoethanol and boiled at 100 °C for 10 minutes. The proteins in the supernatant, containing the cytoplasm of the host and the translocated bacterial proteins, were precipitated by the methanol-chloroform method^68^. The protein pellets obtained at the end of the precipitation protocol were resuspended in the sample buffer previously described and boiled at 95 °C for 10 minutes. The samples were then used for SDS-PAGE.

### Colony-forming unit (CFU) assays

A549 seeded in 24 well plates in technical duplicates, were infected with the indicated strains at a MOI of 1. Two, twenty-four and forty-eight hours post infection the cells were washed twice with DPBS and lysed with 1 mL of 0.1% saponin in DPBS by pipetting up and down. The samples were vortexed, incubated 10 minutes and vortexed again. For each samples, serial dilutions were prepared in DPBS and 10 µL was spotted in triplicate on a CYE plate and incubated at 37 °C. After 3-5 days, colonies were counted and the number of colonies was multiplied by 100 to back-calculate the initial number of CFUs/mL.

### Infection of Galleria mellonella larvae

The virulence of *L. pneumophila* strains was assessed *in vivo* using the *Galleria mellonella* infection model^22^. Strains were cultured on CYE agar plates for four days and then inoculated into AYE medium to an OD600 of 0.3. After 21 hours of growth at 37 °C and 220 rpm, cultures with an OD600 of 3.0-3.5 were diluted in PBS to an OD600 of 1, corresponding to approximately 10^9^ CFU/mL. In each experiment, 10 larvae obtained from VALOMOLIA SAS (Bischheim, France) were injected with 10 µL of bacterial suspension (10^7^ CFU per larva) into the last proleg using a Hamilton precision syringe. Larvae were incubated at 37 °C, and survival was monitored for 72 hours. As a control, 10 larvae were then injected with 10 µL of PBS alone. Each experiment was performed in four independent replicates.

### Cell viability assays

For the resazurin-based assay, cells were seeded in a 96 well plate in technical duplicates and the day after infected with different MOIs of the strain indicated in the different experiment. One hour after the infection, the medium was refreshed with either gentamicin-containing media for cells infected with Lp02 or Lp02 Δ*sidJ* strains or gentamicin-containing media supplemented with different concentrations of dTAG-13 for the Lp02 *dtag-sidJ* strain. After 24 hours, the samples were washed twice with DPBS to remove any residual extracellular bacteria and incubated with media containing PrestoBlue Cell Viability Reagent (Thermo Fisher Scientific) diluted 1:10. The samples were incubated 15 minutes in a 5% CO_2_ humidified atmosphere at 37 °C and then measured in a microplate reader. Samples without cells were used to measure the background. The background was subtracted and the data normalized on the uninfected controls.

For the Trypan Blue assay, cells were seeded in 6 well plates and processed for infection and treatment as described for the resazurin-based assay. After 24 hours, the samples were trypsinized and resuspended in media. Ten microliters of the cell suspension were mixed with

10 µL of Trypan Blue Dye 0.4% solution (Bio-Rad) and loaded in a Buerker-Tuerk chamber. Trypan Blue-positive cells were counted as dead cells. Cells incubated with 0.25% Triton X-100 for 5 minutes were used as a positive control. The number of total cells and dead per milliliter was determined by multiplying the counted cells per 20,000 and then multiplied by the volume of cell suspension. The percentage of dead cells was reported in the plots.

### Cloning and plasmids

The reference sequence of SidJ was previously published^14^. SidJ insert flanked by attB sites was produced by using PCR and then introduced into pDONR223 using the BP Clonase Reaction Kit (Invitrogen) to generate pENTR-SidJ. This entry clone was used to transfer SidJ into pcDNA3.1-N-HA, pLEX_305-N-dTAG and pcDNA-Dest53-3x-HA-ultraID Gateway destination vectors using the LR Clonase Reaction Kit (Invitrogen). pLEX_305-N-dTAG was a gift from James Bradner and Behnam Nabet (Addgene plasmid # 91797). The pCWK plasmid was generated by removing the 3xFlag-SV40-NLS-Cas9-NucNLS cassette of pCW-Cas9. pCW-Cas9 was a gift from Eric Lander and David Sabatini (Addgene plasmid # 50661). The HiBiT-SidJ or HiBiT-dTAG-SidJ inserts were amplified by PCR and cloned into pCWK by NEBuilder HiFi DNA Assembly (New England Biolabs). pHR-scFv-GCN4-mStayGold-GB1-dWPRE was a gift from Marvin Tanenbaum (Addgene plasmid # 231598). The pZL507-dTAG-HA-HA-SidJ plasmid was generated by ligating the BamHI and SalI insert obtained from pLEX_305-N-dTAG-SidJ plasmid into the pZL507 plasmid^65^. For the SunTag assay, we switched the pZL507 plasmid antibiotic resistance to kanamycin and then added the 24xSunTag by using NEBuilder HiFi DNA Assembly (New England Biolabs). The final plasmid sequence was verified by full plasmid sequencing (Microsynth).

### HiBiT assay

HiBiT reporter cell lines were seeded using a multidrop dispenser (Thermo Fisher Scientific) in white 384 well plates (Grenier, 2,000 cells per well for A549 cells and 5,000 cells per well for THP-1) in 50 µL of the appropriate media supplemented with 1 µg/mL doxycycline (Takara Bio). After 24 hours, the cells were treated with a dose response of dTAG-13 and dTAG-13-neg using Echo Acoustic Dispenser (Beckman Coulter) and incubated for 6 hours in a 5% CO2 humidified atmosphere at 37 °C. The plates were cooled down to RT for 10 minutes and 50 µL of Nano-Glo HiBiT Lytic Detection System (Promega) as manufacturer’s instructions. Lysis was allowed by gentle mixing the plates for 5 minutes followed by 10 minutes incubation. Luminescence was measured with a PHERAstar FS microplate reader (BMG Labtech). All the samples were normalized on the DMSO treated controls.

### TUBE 2 pulldown

HEK293T cells were transfected with pcDNA3.1-N-HA-SidJ. The day after seeded in 10 cm dishes for the experiment and treated as indicated. The cells were lysed in 50 mM TRIS, 150 mM NaCl, 1 mM ethylenediaminetetraacetic acid (EDTA), 1% Triton X-100 and freshly added 10 mM NEM and EDTA-free protease inhibitors (Roche). The lysates were homogenized by using an insulin syringe. After 30 minutes of incubation on ice, the lysates were centrifuged at 12,000 x *g* at 4 °C for 20 minutes and 5 % of the supernatant were kept as input control. The rest of the lysate was incubated with TUBE 2 agarose beads (Life Sensors) at 4 °C overnight. The next day, samples were centrifuged as manufacturer’s instructions to sediment the beads, the supernatant was removed and washed with ice cold 0.3% Triton X-100 lysis buffer. After 5 washes, the beads and the input where resuspended in Laemmli sample buffer (Bio-Rad) 1X supplemented with 10% 2-mercaptoethanol and boiled at 95 °C for 10 minutes. The denatured samples were processed for SDS-PAGE and WB.

### In cell ubiquitination assay

HEK293T cells were transfected with pcDNA3.1-N-HA-SidJ and Myc-ubiquitin. The next day, the cells were seeded in 10 cm dishes for the experiment and treated as indicated. The cells were lysed in 50 mM TRIS, 150 mM NaCl, 1 mM EDTA, 1% Triton X-100 and freshly added 10 mM N-ethylmaleimide (NEM) and EDTA-free protease inhibitors (Roche). The lysates were homogenized by using an insulin syringe. After 30 minutes of incubation on ice, the lysates were centrifuged at 12,000 x *g* at 4 °C for 20 minutes and 5% of the supernatant were kept as input control. The rest of the lysate was divided in two parts and incubated with either Myc-Trap Agarose (ChromoTek) or HA-agarose beads (Sigma-Aldrich) at 4 °C overnight. The next day, samples were centrifuged as manufacturer’s instructions to sediment the beads, the supernatant was removed and washed with ice cold 0.3%Triton X-100 lysis buffer. After 3 washes, the beads and the input where resuspended in Laemmli sample buffer (Bio-Rad) 1X supplemented with 10% 2-mercaptoethanol and boiled at 95 °C for 10 minutes. The denatured samples were processed for SDS-PAGE and WB.

### SDS-PAGE and Western blotting

All the samples processed for SDS-PAGE were mixed with Laemmli sample buffer (Bio-Rad) supplemented with 2.5% 2-mercaptoethanol and boiled at 95 °C for 10 minutes. Denatured samples were loaded into 4-20% Mini-PROTEAN TGX Stain-Free Protein Gels (Bio-Rad) for SDS-PAGE and were transferred to methanol-activated polyvinylidene fluoride (PVDF) membranes (Amersham Hybond P, 0.45 µm). Membranes were blocked for 1 hour in 5% powdered milk blotting grade (Carl Roth) in TBS containing 0.1% Tween-20 (TBS-T) and incubated overnight at 4 °C with the indicated primary antibody diluted in blocking buffer. The same blocking buffer was used for the secondary antibodies that were incubated 1 hour at RT. The signal was detected by Western ECL substrate (Santa Cruz Biotechnology) using the ChemiDoc automated detection system (Bio-Rad).

### Immunofluorescence

Cells were seeded either on 12 millimeter diameter glass coverslips or in black 96 well plates (Grenier) and treated or infected accordingly. Cells were washed twice in DPBS and fixed with 4% paraformaldehyde for 15 minutes at RT. Infected cells were fixed for 30 minutes to ensure bacterial inactivation. Cells were washed 3 times with DPBS and stored at at 4 °C. Cells were permeabilized with 0.1% saponin in DPBS for 30 seconds and then 1 hour in 0.1% saponin, 5% bovine serum albumin (BSA, Carl Roth) in DPBS (blocking buffer) for 1 hour. Primary antibodies were diluted in blocking buffer and incubated with the samples overnight at 4 °C. After 3 washes with 0.1% saponin in DPBS, samples were incubated with secondary antibodies and 4’,6-diamidino-2-phenylindole (DAPI, Merck) diluted in blocking buffer for 1 hour at RT in the dark. Samples were washed 3 times with 0.1% saponin in DPBS and twice with DPBS. Slides were mounted onto glass slides using a mounting medium and imaged with Zeiss LSM 780 confocal microscope or Leica Stellaris 8 Falcon confocal micrscope platform (applying lightening deconvolution settings) using 60X oil immersion lens and Keyence BZ-X810 fluorescence microscope. Cell Voyager CQ1 spinning disk confocal imaging cytometer (Yokogawa) was used to image 96 well plates and CellPathfinder (Yokogawa) was used for the analysis. Images were processed with ImageJ software.

### Flow cytometry

THP-1 HiBiT-dTAG-SidJ were treated with DMSO or 450 nM dTAG-13 for 6, 12 and 24 hours for the pSILAC immunopeptidomics experiment. At each time point, 2 million of cells from each sample was used to test HLA expression by flow cytometry. Cells were washed twice with PBS 2% BSA (flow cytometry buffer), split in two tubes and incubated 30 minutes on ice with or without APC anti-HLA-A, B, C antibody (311410, Biolegend) diluted 1:50 in 100 µL of flow cytometry buffer buffer. After one wash with 1 mL of flow cytometry buffer, cells were resuspended in 200 µL of flow cytometry buffer. Data acquisition was performed with a Sony SH800S Cell Sorter on 50,000 events in the single cell gating. Data were analysed with Floreada software.

### Antibodies

The following primary antibodies were used in this study: anti-HA-tag (11867423001, Roche, 1:1000), anti-GFP (632592, Living Colors, 1:1000), anti-GAPDH (2118, Cell Signaling Technology, 1:1000), anti-ubiquitin P4D1 (3936, Cell Signaling Technology, 1:1000), anti-ubiquitin Ubi-1 (ab7254, Abcam, 1:1000), anti-HIF1alfa (610959, BD, 1:1000), anti-Myc-Tag 9B11 (2275, Cell Signaling Technology, 1:1000), anti-*Legionella* (PA1-7227, Thermo Fisher Scientific, 1:1000), anti-CRBN (NBP1-91810, Novis Biologicals, 1:1000), anti-ICDH (ABS2090, Merck, 1:2000), anti-calnexin (MA3-027, Invitrogen, 1:300), anti-RAB1B (67837-1-Ig, Proteintech, 1:400); Phalloidin Alexa Fluor 555 (A34055, Thermo Fisher Scientific, 1:500).

Secondary antibodies used for WB were horseradish peroxidase-conjugated anti-rabbit (1:2,500, Dako), anti-rat (1:2,500, Cell Signaling Technology) and m-IgGk BP-HRP (1:2,500, Santa Cruz Biotechnology).

Secondary antibodies used for immunofluorescence were anti-rat Alexa Fluor 647 (A-21247; Life Technologies, 1:200), anti-rabbit Alexa Fluor 555 (Invitrogen, A-31572, 1:200), anti-rabbit Alexa Fluor 488 (Invitrogen A-21206, 1:200) and anti-mouse Alexa Fluor 488 (Invitrogen, A-11001, 1:200).

### Mass spectrometry sample preparation (whole-cell proteomics on HEK293T dTAG-SidJ)

HEK293T transiently transfected with 2 µg of pLEX_305-N-dTAG-SidJ and seeded in a 6 well plate. The day after, cells were treated with either DMSO or 0.5 µM dTAG-13 for 6 hours. Cells were washed 3 times in ice-cold DPBS, lysed in lysis buffer (2% SDS, 50 mM Tris pH 8.5, 10 mM TCEP, 40 mM CAA, supplemented with protease inhibitor cocktail and phosphatase inhibitors), sonicated at 4 °C in a Bioruptor Pico2 (30/30, 10 cycles) and boiled at 95 °C for 10 minutes. Proteins were precipitated using methanol-chloroform and resuspended in 8 M urea, 50 mM Tris pH 8.5. Proteins were digested with 1:50 w/w LysC (Wako Chemicals) and 1:100 w/w trypsin (Promega) overnight at 37 °C after dilution to a final urea concentration of 1 M using 50 mM Tris pH 8.5. Digested peptides were then acidified (pH 2-3) using trifluoroacetic acid (TFA) and purified using C18 SepPak columns (Waters). Desalted peptides were dried and resuspended in TMT-labeling buffer composed of 200 mM EPPS pH 8.2, 20% ACN. Ten micrograms of peptides per condition were subjected to TMT labeling with 1:2.5 peptide TMT ratio (w/w) for 1 hour at RT. The labeling reaction was quenched by addition of hydroxylamine to a final concentration of 0.5% and incubation at RT for 15 minutes. Successful TMT labeling was verified by mixing equimolar ratios of peptides and subjecting the mix to single shot LC-MS/MS analysis. Peptides were fractionated using high-pH liquid-chromatography on a micro-flow HPLC (Dionex U3000 RSLC, Thermo Fisher Scientific). Forty-five micrograms of pooled and purified TMT-labelled peptides resuspended in Solvent A (5 mM ammonium-bicarbonate, 5% ACN) were separated on a C18 column (XSelect CSH, 1 mm x 150 mm, 3.5 µm particle size; Waters) using a multistep gradient from 3-60% Solvent B (5 mM ammonium-bicarbonate, 90% ACN) over 65 minutes at a flow rate of 30 µL/minutes. Eluting peptides were collected every 43 seconds from minute 2 for 69 minutes into a total of 96 fractions, which were cross-concatenated into 24 fractions. Pooled fractions were dried in a vacuum concentrator and resuspended in 2% ACN, 0.1% TFA for LC-MS analysis.

### Mass spectrometry data acquisition (whole-cell proteomics on HEK293T dTAG-SidJ)

Tryptic peptides were analyzed on an Orbitrap Fusion Lumos coupled to an easy nLC 1200 (Thermo Fisher Scientific) using a 25 cm long, 75µm ID fused-silica column packed in house with 1.9 µm C18 particles (Reprosil pur, Dr. Maisch) and kept at 50 °C using an integrated column oven (Sonation). HPLC solvents consisted of 0.1% Formic acid in water (Buffer A) and 0.1% Formic acid, 80% ACN in water (Buffer B). Assuming equal amounts in each fraction, 0.4 µg of peptides were eluted by a non-linear gradient from 7% to 40% Buffer B over 90 minutes, followed by a stepwise increase to 90% Buffer B in 6 minutes, which was held for another 9 minutes. A synchronous precursor selection (SPS) multi-notch MS3 method was used to minimize ratio compression as previously described^69^. Full scan MS spectra (350-1400 m/z) were acquired with a resolution of 120,000 at m/z 200, maximum injection time of 100 ms and AGC target value of 4 x 10^5^. The 10 most intense precursors with a charge state between 2 and 6 per full scan were selected for fragmentation (“Top Speed” with a cycle time of 1.5 seconds) and isolated with a quadrupole isolation window of 0.7 Th. MS2 scans were performed in the Ion trap (Turbo) using a maximum injection time of 50 ms, AGC target value of 15,000 and fragmented using CID with a normalized collision energy (NCE) of 35%. MS3 acquisition was performed on the 10 most intense MS2 fragment ions with an isolation window of 0.7 Th (MS) and 2 m/z (MS2). Ions were fragmented using HCD with an NCE of 50% and analyzed in the Orbitrap with a resolution of 50,000 at m/z 200, scan range of 100-500 m/z, AGC target value of 150,000 and a maximum injection time of 86 ms. Repeated sequencing of already acquired precursors was limited by setting a dynamic exclusion of 60 seconds and 7 ppm and advanced peak determination was deactivated. All spectra were acquired in centroid mode.

### Mass spectrometry data analysis (whole-cell proteomics on HEK293T dTAG-SidJ)

MS raw data were analyzed using MaxQuant (v2.4.2)^70,71^. Acquired spectra were searched against the human reference proteome (Taxonomy ID 9606) downloaded from UniProt (14-02-2023; 20,206 entries) and a collection of common contaminants using the Andromeda search engine integrated in MaxQuant^70,71^. Identifications were filtered to obtain false discovery rates (FDR) below 1% for both peptide spectrum matches (PSM; minimum length of 7 amino acids) and proteins using a target-decoy strategy^72^. For all searches, carbamidomethylated cysteine was set as a fixed modification and oxidation of methionine and N-terminal protein acetylation as variable modifications, allowing up to 5 modifications per peptide. For TMT-based proteome analysis, the type was set to Reporter ion MS3 with TMT correction factors and a reporter mass tolerance of 0.003 Da. Trypsin/P was set as a specific proteolytic enzyme, allowing up to two missed cleavages.

### Mass spectrometry sample preparation (SidJ proximity proteomics)

HEK293T cells were seeded in 10 cm dishes, transiently transfected with 10 µg of pcDNA-Dest53-3x-HA-ultraID-SidJ using GeneJuice (Merck) and 24 hours after transfection treated with 50 µM biotin for 30 minutes. Cells were harvested and washed 3 times in ice cold DPBS before adding lysis buffer (50 mM Tris, 150 mM NaCl, 0,1% SDS, 0,5% sodium deoxycholate, 1% Triton X-100, protease inhibitor cocktail). After 30 minutes of incubation on ice, the lysates were centrifuged at 12,000 x *g* at 4 °C for 20 minutes and 5% of the supernatant were kept as input control. The cleared lysates were incubated with Pierce NeutrAvidin agarose (Thermo Fisher Scientific) for 2 hours at 4 °C and the biotinylated proteins were pulled down and washed 3 times with lysis buffer. Protein-bound NeutrAvidin beads were incubated with 20 µL SDC buffer (3% sodium deoxycholate in 50 mM Tris-HCl pH 8.5) and heated for 5 minutes at 65 °C, after which the supernatant was collected. This step was repeated one more time to get elute of 40 µL. Further, reduction and alkylation were performed using 5 µL of 5 mM TCEP, 20 mM CAA in 50 mM Tris-HCl pH 8.5 at 95 °C for 10 minutes. Trypsin (500 ng ) in 45 µL 50 mM Tris-HCl (pH 8.5) was added to each sample and kept it for digestion at 37 °C overnight. The digestion was stopped upon addition of 150 µL of 1% TFA in isopropanol. Peptide clean-up was performed using SDB-RPS stage tips (Sigma-Aldrich). Peptides were added to stage tips and washed first with 1% TFA in isopropanol and then with 0.2% TFA in water. Lastly, peptides were eluted in 80% ACN plus 1.25% ammonia and dried in vacuum concentrator.

### Mass spectrometry data acquisition (SidJ proximity proteomics)

Dried peptides were resuspended in 2% ACN with 0.1% TFA and used for LC-MS2 analysis on a QExactive HF mass spectrometer coupled to an easy nLC 1200 (Thermo Fisher Scientific) fitted with a 35 cm long, 75 µm ID fused-silica column packed in house with 1.9 µm C18 particles (Reprosil pur, Dr. Maisch). The column was maintained at 40 °C using an integrated column oven (Sonation). Peptides were eluted in a non-linear gradient of 5-40% ACN over 60 minutes and sprayed into the mass spectrometer equipped with a nanoFlex ion source (Thermo Fisher Scientific). Full-scan MS spectra (300–1,650 m/z) were acquired in profile mode at a resolution of 60,000 at m/z 200, a maximum injection time of 20 ms and an AGC (automatic gain control) target value of 3 × 106. Up to 10 of the most intense peptides per full scan were isolated using a 1.4-Th window for fragmentation by higher energy collisional dissociation (NCE of 27). MS/MS spectra were acquired in centroid mode with a resolution of 30,000, a maximum injection time of 54 ms and an AGC target value of 1 × 10^5^. Single charged ions, ions with a charge state of more than seven and ions with unassigned charge states were not considered for fragmentation, and dynamic exclusion was set to 20 seconds to minimize the acquisition of fragment spectra representing already acquired precursors.

### Mass spectrometry data analysis (SidJ proximity proteomics)

MS raw data were analyzed using FragPipe v21.1, with MSFragger v.4.0^73^ and Philosopher v.5.1.0^74^. The built-in workflow “LFQ-MBR” was used with a precursor mass tolerance of 20 ppm and fragment mass tolerance of 20 ppm. The human proteome database used by FP (ID: UP000005640, 14/10/2024) comprised of 20,468 reviewed sequences only and their corresponding decoys, including common contaminant proteins. Identifications were filtered to obtain FDR below 1% for both peptide spectrum matches (minimum peptide length of 7) and proteins using a target-decoy strategy. For all searches, carbamidomethylated cysteine was set as a fixed modification and oxidation of methionine and N-terminal protein acetylation as variable modifications with allowing up to 3 modifications per peptide. Strict trypsin cleavage was set as protein digestion rule. Label-free quantification was performed using IonQuant v.1.10.27^75^. Data were further processed using FragPipe Analyst^76^. Subsequently, the data were plotted in R using custom scripts.

### Flag-CRBN ProxiCapture

Purified Flag-CRBN was conjugated to Flag magnetic beads (Pierce, A36797) in IP buffer (50 mM Tris pH-7.5, 120 mM NaCl, 0.1% NP40, 0.5 mM EDTA) for 1 hour at 40 °C on a rotating shaker, before addition of DMSO or 1 µM dTAG-13 for 30 minutes at 40 °C. Subsequently, 1 mg of freshly prepared protein lysate from Lp02 *dtag-sidJ* strain was added to the prepared beads in IP lysis buffer (50 mM Tris pH-7.5, 120 mM NaCl, 0.1% NP40, 0.5 mM EDTA, protease inhibitors, phosphatase inhibitors and NEM) for 1 hour at 40 °C while rotating. The beads were washed three times with IP buffer and afterwards used either for WB or trypsin digestion followed by LC-MS2 analysis.

### Mass spectrometry sample preparation (ProxiCapture)

Protein-bound flag-CRBN beads were incubated with 20 µL SDC buffer (3% sodium deoxycholate in 50 mM Tris-HCl pH 8.5) and heated for 5 minutes at 65 °C and supernatant was collected. This step was repeated one more time to get eluate of 40 µL. Further, reduction and alkylation were performed using 5 µL of 5 mM TCEP, 20 mM CAA in 50 mM Tris-HCl pH 8.5 at 95 °C for 10 minutes. Trypsin (500 ng) in 45 µL of 50 mM Tris-HCl (pH 8.5) was added to each sample and kept it for digestion at 37 °C overnight. The digestion was stopped upon addition of 150 µL of 1% TFA in isopropanol. Peptide clean-up was performed using SDB-RPS stage tips (Sigma-Aldrich). Peptides were added to stage tips and washed first with 1% TFA in isopropanol and then with 0.2% TFA in water. Lastly, peptides were eluted in 80% ACN plus 1.25% ammonia and dried in vacuum concentrator.

### Mass spectrometry data acquisition (ProxiCapture)

Dried peptides were resuspended in 2% ACN with 0.1% TFA and used for LC-MS2 analysis on a QExactive HF mass spectrometer coupled to an easy nLC 1200 (Thermo Fisher Scientific) fitted with a 35 cm long, 75 µm ID fused-silica column packed in house with 1.9 µm C18 particles (Reprosil pur, Dr. Maisch). The column was maintained at 40 °C using an integrated column oven (Sonation). Peptides were eluted in a non-linear gradient of 5-40% ACN over 60 minutes and sprayed into the mass spectrometer equipped with a nanoFlex ion source (Thermo Fisher Scientific). Full-scan MS spectra (300-1,650 m/z) were acquired in profile mode at a resolution of 60,000 at m/z 200, a maximum injection time of 20 ms and an AGC (automatic gain control) target value of 3 × 106. Up to 10 of the most intense peptides per full scan were isolated using a 1.4-Th window for fragmentation by higher energy collisional dissociation (NCE of 27). MS/MS spectra were acquired in centroid mode with a resolution of 30,000, a maximum injection time of 54 ms and an AGC target value of 1 × 10^5^. Single charged ions, ions with a charge state of more than seven and ions with unassigned charge states were not considered for fragmentation, and dynamic exclusion was set to 20 seconds to minimize the acquisition of fragment spectra representing already acquired precursors.

### Mass spectrometry data analysis (ProxiCapture)

MS raw data were analyzed using FragPipe v21.1, with MSFragger v.4.0^73^ and Philosopher v.5.1.0^74^. The built-in workflow “LFQ-MBR” was used with a precursor mass tolerance of 20 ppm and fragment mass tolerance of 20 ppm. The *L. pneumophila* proteome database used by FP (ID: UP000000609, 15/11/2024) comprised of 522 reviewed sequences only and their corresponding decoys, including common contaminant proteins. Identifications were filtered to obtain FDR below 1% for both peptide spectrum matches (minimum peptide length of 7) and proteins using a target-decoy strategy. For all searches, carbamidomethylated cysteine was set as a fixed modification and oxidation of methionine and N-terminal protein acetylation as variable modifications with allowing up to 3 modifications per peptide. Strict trypsin cleavage was set as protein digestion rule. Label-free quantification was performed using IonQuant v.1.10.27^75^. Data were further processed using FragPipe Analyst^76^. Subsequently, the data were plotted in R using custom scripts. Proteins that are predicted to be secreted by *L. pneumophila*^10^ are highlighted in green in the Volcano plot.

### Proteomics of the saponin extracted fraction

Cells were washed three times with PBS and lysed with lysis buffer (2% SDS, 50 mM Tris-HCl pH 8.5, 10 mM TCEP, 40 mM chloroacetamide and protease inhibitor cocktail tablet (EDTA-free, Roche). Samples were incubated for 10 minutes at 95 °C before and after sonication with at 30s ON/ 30s OFF pulse for 10cycles to shear genomic DNA. Proteins were precipitated using 3 volumes of ice-cold methanol, 1 volume chloroform and 2.5 volumes water. After centrifugation at 14,000 x *g* for 15 minutes at 4 °C, the upper aqueous phase was aspirated, and 3 volumes of ice-cold methanol were added. Samples were mixed and proteins pelleted by centrifugation at 14,000 x *g* for 5 minutes at 4 °C. Supernatant was discarded and pellets washed one additional time with ice-cold methanol. Protein pellets were dried at RT for further use. Proteins were resuspended in 8 M Urea, 50mM Tris pH 8.2 and protein concentration determined using a BCA assay with BSA as the standard (Thermo Fisher Scientific). 50 µg of protein from each sample were diluted to 0.8 M urea using digestion buffer (50mM Tris pH 8.2) and incubated with LysC (Wako Chemicals) at 1:50 (w/w) ratio and Trypsin (Promega, V5113) at 1:100 (w/w) ratio overnight at 37 °C. Digests were acidified using trifluoroaceticacid (TFA) to 0.5% and peptides purified using SepPak tC18 columns (Waters, WAT054955). Material was activated with methanol, followed by a wash with 80% ACN, 0.1% TFA and equilibration with 0.1% TFA. Samples were resuspended in 0.1% TFA and loaded to resin material. Peptides were washed with 0.1% TFA and eluted with 60% ACN. Eluted peptides were dried, resuspended in TMT labelling buffer (0.1 M EPPS pH 8.2, 20% ACN) and peptide concentration determined by micro-BCA (Thermo Fisher Scientific, 23235). Ten micrograms of peptides per sample were mixed with TMTpro reagents (Thermo Fisher Scientific) in a 1:2.5 (w/w) ratio (2.5 µg TMT reagent per 1 µg peptide).

Reactions were incubated for one hour at RT and after verification of labelling efficiency (>98%) and mixing ratios by LC-MS analysis of a test pool comprising 1/20th of each sample, labelling was quenched by addition of hydroxylamine to a final concentration of 0.5% and incubation at RT for 15 minutes. Labelled peptides were pooled according to determined mixing ratios to achieve the same total peptide intensity in each sample and desalted by SepPak (tC18, 50 mg, Waters). Material was activated with methanol, followed by a wash with 80% ACN, 0.1% TFA and equilibration with 3% ACN, 0.1% TFA. Samples were resuspended in 3% ACN, 0.1% TFA and loaded to resin material. Peptides were washed with 3% ACN, 0.1% TFA and eluted with 60% ACN and dried again. For high pH reversed phase fractionation on a Dionex analytical HPLC, 500 µg of pooled and purified TMT labelled samples were resuspended in 10 mM ammonium-bicarbonate (ABC), 5% ACN, and separated on a 250 mm long C18 column (Aeris Peptide XB-C18, 4.6 mm ID, 2.6 µm particle size; Phenomenex) using a multistep gradient from 100% Solvent A (5% ACN, 10 mM ABC in water) to 60% Solvent B (90% ACN, 10 mM ABC in water) over 70 minutes. Eluting peptides were collected every 45 seconds into a total of 96 fractions, which were cross-concatenated into 24 fractions and dried in a vacuum concentrator and resuspended in 2% ACN, 0.1% TFA for LC-MS analysis.

### LC-MS analysis (saponin extracted fraction)

Tryptic peptides were analyzed on an Orbitrap Lumos coupled to an easy nLC 1200 (ThermoFisher Scientific) using a 35 cm long, 75 µm ID fused-silica column packed in house with 1.9 µm C18 particles (Reprosil pur, Dr. Maisch), and kept at 50 °C using an integrated column oven (Sonation). HPLC solvents consisted of 0.1% Formic acid in water (Buffer A) and 0.1% Formic acid, 80% ACN in water (Buffer B). Assuming equal amounts in each fraction, 500 ng (24F)/1 µg (8F) of peptides were eluted by a non-linear gradient from 7 to 40% B over 90 minutes, followed by a stepwise increase to 90% B in 6 minutes which was held for another 9 minutes. SPS multi-notch MS3 method was used to minimize ratio compression as previously described^69^. Full scan MS spectra (350-1400 m/z) were acquired with a resolution of 120,000 at m/z 200, maximum injection time of 100 ms and AGC target value of 4 x 10^5^. The most intense precursors with a charge state between 2 and 6 per full scan were selected for fragmentation (“Top Speed” with a cycle time of 1.5 seconds) and isolated with a quadrupole isolation window of 0.7 Th. MS2 scans were performed in the Ion trap (Turbo) using a maximum injection time of 50ms, AGC target value of 1.5 x 10^4^ and fragmented using CID with a NCE of 35%. SPS-MS3 scans for quantification were performed on the 10 most intense MS2 fragment ions with an isolation window of 0.7 Th (MS) and 2 m/z (MS2). Ions were fragmented using HCD with an NCE of 65% (TMTclassic)/ 50% (TMTpro) and analysed in the Orbitrap with a resolution of 50,000 at m/z 200, scan range of 100-500 m/z, AGC target value of 1.5 x10^5^ and a maximum injection time of 86 ms. Repeated sequencing of already acquired precursors was limited by setting a dynamic exclusion of 60 seconds and 7 ppm and advanced peak determination was deactivated. All spectra were acquired in centroid mode.

### Mass Spectrometry data processing (saponin extracted fraction)

MS raw data were analyzed using FragPipe v21.1, with MSFragger v.4.0^73^ and Philosopher v.5.1.0^74^. The built-in workflow “TMT16-MS3” was used with a precursor mass tolerance of 20 ppm and fragment mass tolerance of 20 ppm. The human proteome database used by FP (ID: UP000005640, 25/07/2026) comprised of 20,468 reviewed sequences only and their corresponding decoys, including common contaminant proteins. Identifications were filtered to obtain FDR below 1% for both peptide spectrum matches (minimum peptide length of 7) and proteins using a target-decoy strategy. For all searches, carbamidomethylated cysteine was set as a fixed modification and oxidation of methionine and N-terminal protein acetylation as variable modifications with allowing up to 3 modifications per peptide. Strict trypsin cleavage was set as protein digestion rule. Label-free quantification was performed using IonQuant v.1.10.27^75^. Data were further processed using FragPipe Analyst^76^. Statistical analyses were performed on biological triplicates (*n* = 3). Differential protein abundance between treatment and control samples was assessed using a two-sided moderated *t*-test implemented in the limma package via FragPipe Analyst. *p*-values were adjusted for multiple hypothesis testing using the Benjamini-Hochberg FDR procedure. Data were visualized in R using custom scripts. Exact *p-*values and log2 fold changes (log2 FC) are reported in the corresponding figures or Supplementary Data.

### Qualitative immunopeptidomics

THP-1 HiBiTdTAG-SidJ were treated with DMSO or 150 nM dTAG-13 for 6 hours. The cells (100 million per condition) were washed three times with ice cold PBS, snap frozen and stored at -80 °C. Immunopeptidomic analysis was performed as described previously^77^. Cells were lysed in 2 mL of lysis buffer per 100 x 10^6^ cells^78^ for 60 minutes on ice, followed by centrifugation at 16,000 x *g* for 10 minutes at 4 °C. Immunoaffinity purification was performed by repeatedly loading cleared cell lysates on preconditioned wells of a 96-well filter plate (Waters) containing 100 µL W6-32 (provided by Hans Georg Rammensee, Tübingen) bound sepharose beads (Thermo Fisher Scientific) per sample. After multiple washing steps, peptide-MHC complexes were eluted with 1% TFA and freeze-dried. MHC-peptides were purified using MAYI-ODS (mz Analysentechnik) solid phase extraction tips^77^. Peptides were dissolved in 10 µL of 2% acetonitrile containing 0.1% formic acid and analysed by nanoLC–MS/MS using a Vanquish Neo nanoLC system coupled to an Orbitrap Ascend mass spectrometer (both Thermo Fisher Scientific). Mobile phases consisted of solvent A (0.1% formic acid in water) and solvent B (80% acetonitrile containing 0.1% formic acid). Samples were injected at a volume of 4 µL and loaded at a constant pressure of 950 bar using 5 µL of solvent A onto an in-house packed fused-silica column (35 cm × 75 µm inner diameter) containing 1.9 µm ReproSil-Pur C18 particles (Dr. Maisch). The column was maintained at 40 °C using a column oven (Sonation). Peptides were separated at 400 nL/min using a gradient from 5 to 32% B over 60 minutes and from 32 to 60% B over 5 minutes, followed by a 10 minute wash at 95% B and re-equilibration, resulting in a total run time of 80 minutes. Electrospray ionization was performed using a Nanospray Flex Ion Source with the laser-pulled tip of the analytical capillary serving as the emitter, at a spray voltage of 1.8 kV.

Mass spectra were acquired in positive-ion mode using data-dependent acquisition with a cycle time of 1.5 seconds and internal calibration using a lock mass at m/z 445.12003. Full-scan MS spectra were recorded in profile mode over m/z 250–1600 at an Orbitrap resolution setting of 120,000, with an automatic gain control (AGC) target of 1 × 10⁶ (normalized target, 250%) and automatic control of the maximum injection time. Precursor selection used charge-specific windows of m/z 751–1600 for singly charged ions, m/z 376–801 for doubly charged ions, and m/z 251–534 for triply and quadruply charged ions. The precursor intensity threshold was 2 × 10⁴. Selected precursors were isolated using a 1.4 m/z window and fragmented by higher-energy collisional dissociation with stepped normalized collision energies of 25, 30 and 35%. MS/MS spectra were recorded in centroid mode at an Orbitrap resolution setting of 30,000, with an AGC target of 7.5 × 10⁴ (normalized target, 150%) and a maximum injection time of 59 ms. Dynamic exclusion was applied for 9 seconds after a single acquisition, using a mass tolerance of ±7 ppm.

### Qualitative immunopeptidomics data analysis

HLA class I peptides were identified using Peptide-PRISM (version 1.1.7) following the workflow previously described^79^. *De novo* peptide sequencing was performed using the DeepNovo algorithm in PEAKS Studio 13.1 (Bioinformatics Solutions Inc.). Raw data refinement was performed with scan merging disabled, precursor correction enabled, a charge range of 1–6, no filtering, default processing enabled, and chimera association enabled. Precursor and fragment mass error tolerances were set to 10 ppm and 0.02 Da, respectively, and no enzyme specificity was applied. Oxidation of methionine, pyroglutamate formation from N-terminal glutamine, and carbamidomethylation of cysteine were included as variable modifications, allowing a maximum of three variable modifications per peptide. Up to ten de novo sequence candidates were reported per candidate list, together with their average local confidence (ALC) scores. With chimera association enabled, multiple candidate lists could be assigned to a single MS/MS spectrum. Results were exported as a single table (deepnovoAllCandidates.csv) for subsequent analysis.

*De novo* sequence candidates were analysed using Peptide-PRISM against the human reference h.ens90. An additional single-sequence FASTA containing the SidJ protein from *L. pneumophila* (874 amino acids) was included in the search^14^. The sequence categories CDS, Extra, UTR5, OffFrame, CDSintoIntron, UTR3, ncRNA, OtherIntoIntron, Intronic and Intergenic were considered. Peptide identifications were filtered at Q < 0.1 using the category- and peptide length-stratified target–decoy approach implemented in Peptide-PRISM. HLA class I binding predictions were performed using NetMHCpan 4.2 for the THP-1 HLA allotypes HLA-A*02:01, HLA-B*15:11 and HLA-C*03:01. Only peptides with a predicted percentile rank ≤ 2% for at least one of these HLA allotypes were retained.

### In vitro priming assay

*In vitro* priming assay was conducted as described earlier^80,81^. Peripheral Blood Mononuclear Cells (PBMCs) were isolated out of HLA-A*02:01 positive buffy coats from healthy donors (provided by Blutspendedienst Hessen Baden-Württemberg). PBMCs were seeded in a 96-well plate (Corning) at a ratio of 1 x 10^6^ cells per mL in X-Vivo 15 medium (Lonza). GM-CSF, IL-4 and Flt-3-ligand were added and cells were incubated for 72 h to induce differentiation of monocytes into dendritic cells (DCs). Monocyte-derived DCs were loaded with the following peptides at a final concentration of 2.5 µM and under adjuvant conditions (LPS, IL-1β, resiquimod): RPL10A (TLYEAVREV), peptide 32 (KTWDQVPFSV) and peptide 33 (ILSEGSVPL), Sars-CoV-2 (YLQPRTFLL), MART1 (ELAGIGILTV) and SidJ (TLIEGTMQL), custom synthesized by JPT. CD8^+^ T cells were isolated from PBMCs using magnetic cell separation (MACS, Miltenyi) and co-cultured with peptide-loaded DCs at a ratio of 4:1 (CD8^+^ T cells:DCs). CD8^+^ T cells were subsequently expended over a period of 10 days. Medium was exchanged every 2-3 days containing IL-2, IL-7 and IL-15 (R&D). On day 11, CD8^+^ T cells were re-seeded at a ratio of 2 x 10^6^ cells per mL supplemented RPMI 1640. Peptides or DMSO were added for re-stimulation (final concentration of 2.5 µM) for 9 h under the presence of anti-CD28 and anti-CD49d antibodies, as well as monensin and brefeldin to inhibit cytokine secretion. Flow cytometry was conducted on a BD Symphony A1 flow cytometer with fixed and permeabilized cells to enable staining of intracellular cytokines TNF-alpha and IFN-gamma (Rea antibodies, Miltenyi).

### BLASTp search and alignment

The BLASTp search of possible CRBN orthologs in *D. discoideum* and *A. castellanii* was conducted using the web-based Uniprot interface to investigate similarities in protein sequences. The E-value threshold was set to a maximum of 10 and a Blosum62 matrix assigned. Protein hits were evaluated based on sequence identity, query coverage, and E-value, with a minimum sequence identity of 25% required. The hits were sorted after increasing E-values. Data was extracted and visualized as SVG file. Furthermore, a reciprocal BLASTp was performed by creating a query for the top hits in *D. discoideum* and *A. castellanii* against the human Uniprot database. For further testing the same parameters were set on the NCBI BLASTp tool and run against the ClusteredNR database. No hits were achieved, so no further visualization was attached. The top-ranking hits, annotated as Gem-associated protein 2 from *D. discoideum* and Zinc finger C3HC4 type domain containing protein from *A. castellanii* were aligned via the web interface of MAFFT version 7. Data was extracted and visualized in Snapgene.

### NetMHCpan predictions

SidJ reference sequence^14^ was used as input to run the analysis with NetMHCpan -4.1^38^. The following settings were used to run the analysis: 9mer peptides, HLA supertype representative, threshold for strong binder 0.5% Rank, threshold for weak binder 2% Rank. Results were processed with GraphPad PRISM.

### Statistical analysis

All the experiments were performed in three biological replicates if not indicated otherwise. Data are presented as mean with error bars indicating standard deviation if not indicated otherwise. Depending on the dataset, we performed the following statistical analysis: Student’s *t*-test (one-tailed or two-tailed), one-way ANOVA or two-way ANOVA. Differences in the means where considered significant when *p*-value < 0.05, the *p*-value is directly reported in the figures. The plots and the statistical measurements were peformed using GraphPad PRISM.

## Resource availability

## Lead contact

Requests for further information and resources should be directed to and will be fulfilled by the lead contact, Ivan Dikic.

## Materials availability

All reagents generated in this study will be available from the lead contact with a completed materials transfer agreement.

## Data availability

All the data reported in this paper will be shared by the lead contact upon request.

The mass spectrometry proteomics data will be available on the ProteomeXchange Consortium^82^ via the PRIDE partner repository^83^ upon publication of the manuscript.

Any additional information required to reanalyize the data reported in this manuscript is available from the lead contact upon request.

This paper does not report original code.

## Acknowledgements

We thank all the members of the Dikic laboratory and the members of the PROXIDRUGS consortium for their support and constructive discussion. We thank J. Vogel for the Lp02 Δ*sidJ* strain. We thank Anne-Claire Jacomin, Antonia Hofmann, Kristin Jordan, Karin Siegmund, Julia Pomirska, Miles Willoughby and Lewis Elson for technical and administrative support. We acknowledge all members of the Centre for Functional Proteomics (Goethe University, Frankfurt), in particular, Martin Adrian-Allgood for measurements and Kristina Wagner for producing LC columns. We thank the Deutsche Forschungsgemeinschaft (German Research Foundation, DFG) for funding: the LC-MS system (easy nLC 1200, Qexactive HF, Project-ID: 259130777, SFB1177 -Selective Autophagy), the LC-MS system (easy nLC1200, Orbitrap Fusion Lumos, FuGG Project-ID: 403765277), SONY SH800S cell sorter (FuGG Project-ID: 515275293) and Cell Voyager CQ1 spinning disk confocal imaging cytometer (FuGG: 512574446) used in this study. The authors thank the Centre for Functional Proteomics (ZFP), Goethe University Frankfurt, for mass spectrometry measurements of the immunopeptidomics experiments. The Vanquish Neo and Orbitrap Ascend LC-MS system used in this study was funded by the European Regional Development Fund (REACT-EU, IWB-EFRE Program Hessen, 20008763). PROXIDRUGS as part of the initiative ‘‘Clusters4Future’’ is funded by the Federal Ministry of Research, Technology and Space BMFTR (03ZU2109IA). This work was supported by the Deutsche Forschungsgemeinschaft (DFG, German Research Foundation) -INST 161/1195-1 FUGG and co-funded by the by the European Union/EFRE, Hessen. S.G. was supported by the Dr. Rolf M. Schwiete-Stiftung.

## Author contribution

I.D. and G.G. conceived the project; G.G. designed, performed and analysed the majority of the experiments; J.M.V. designed and carried out some of the infection experiments and provided support for all the *Legionella* related experiments; H.B. purified CRBN for the ProxiCapture experiment and provided technical expertise for degradation experiments; R.K. designed with G.G. the Ultra-ID and ProxiCapture experiments and performed MS sample preparation and data analysis for both experiments; T.M. designed with G.G. the whole cell proteomics experiment and performed MS samples preparation and data analysis; M.B. and A.S. performed MS sample preparation and analysed the immunopeptidomics experiments under the supervision of A.S.; S.G.T. performed the *Galleria mellonnella* experiment under the supervision of S.G.; M.M. did the cloning of pZL507-dTAG-SidJ; C.L. created the Lp02 *dtag-sidJ* strain under the supervision of Z.Q.L.; D.S. created the SunTag strains under the supervision of H.H.; K.H. generated plasmids; G.G. and I.D. wrote the manuscript with input from all authors.

## Declaration of interestests

The authors declare no competing interests.

## Declaration of Generative AI and AI-assisted technologies in the writing process

The authors used AI-based tools, including ChatGPT, to improve grammar and readability of the text. The authors reviewed and edited all the suggested changes and take full responsibility for the content of the manuscript.

## Supplementary Figures

**Supplementary Figure 1.**
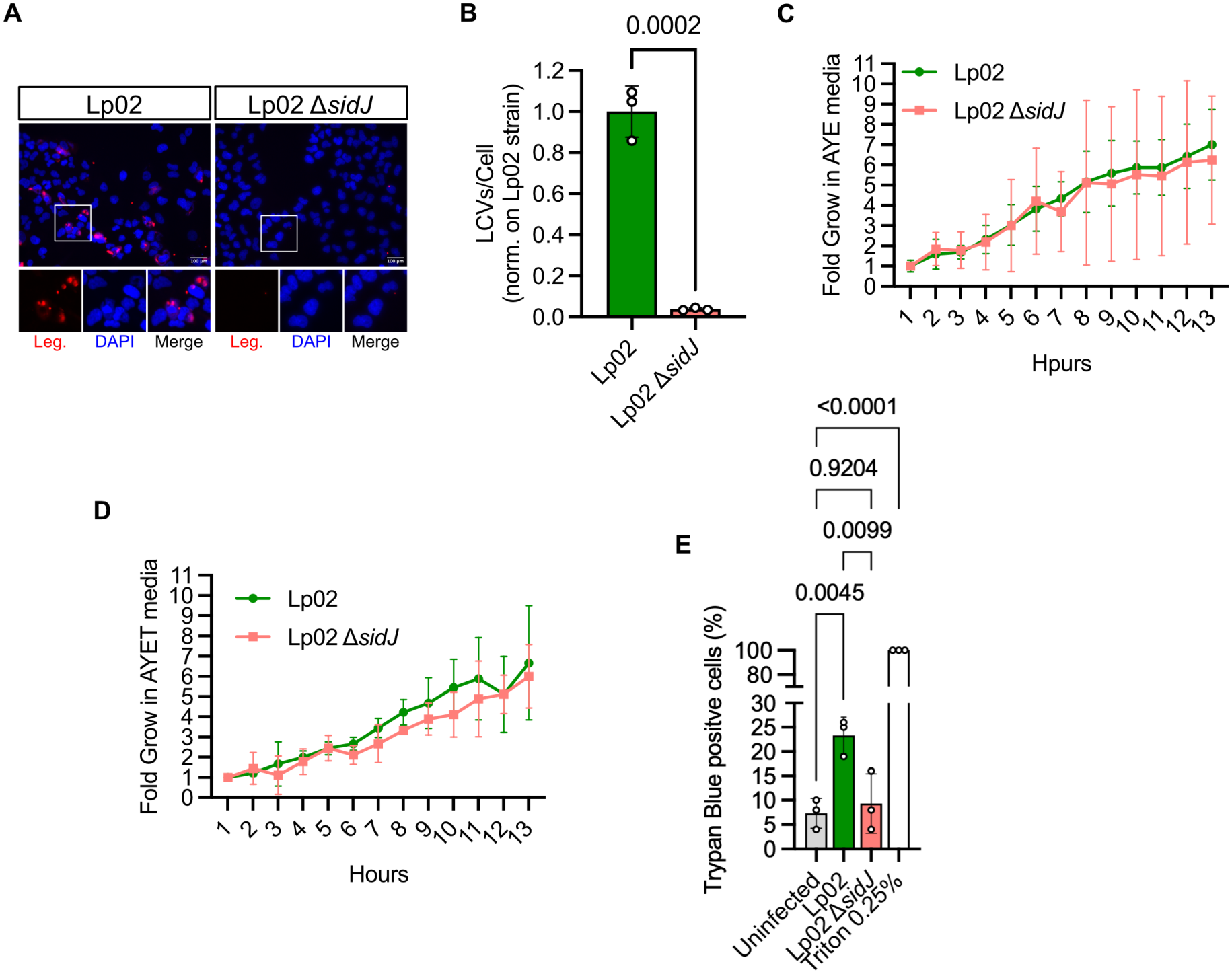
The role of SidJ in *L. pneumophila* proliferation outside and within host cells. (A) Representative images of immunofluorescence of A549 cells infected with Lp02 and Lp02 Δ*sidJ* (MOI of 1) in gentamicin-containing media. Fixed cells were probed with anti-*Legionella* antibody (in red) and DAPI (in blue). Scale bar: 100 µm. (B) Quantification of the number of LCVs per cell from panel A. Data are presented as the mean with error bars indicating the SD. Statistical significance was evaluated by a Student‘s *t*-test (*n* = 3). (C) Growth curves of Lp02 (*n* = 3) and Lp02 Δ*sidJ* (*n* = 2) in AYE media. (D) Growth curves of Lp02 and Lp02 Δ*sidJ* in AYET media (*n* = 2). (E) Trypan Blue assay of A549 cells uninfected or infected with Lp02 or Lp02 Δ*sidJ* in gentamicin-containing medium with MOI of 0.37, 1.1, 3.3, 10 and 30. Data are presented as the mean with error bars indicating the SD. Cells incubated with Triton X-100 (0.25%) were used as a positive control for Trypan Blue staining. Statistical significance was evaluated by a one-way ANOVA (*n* = 3).

**Supplementary Figure 2.**
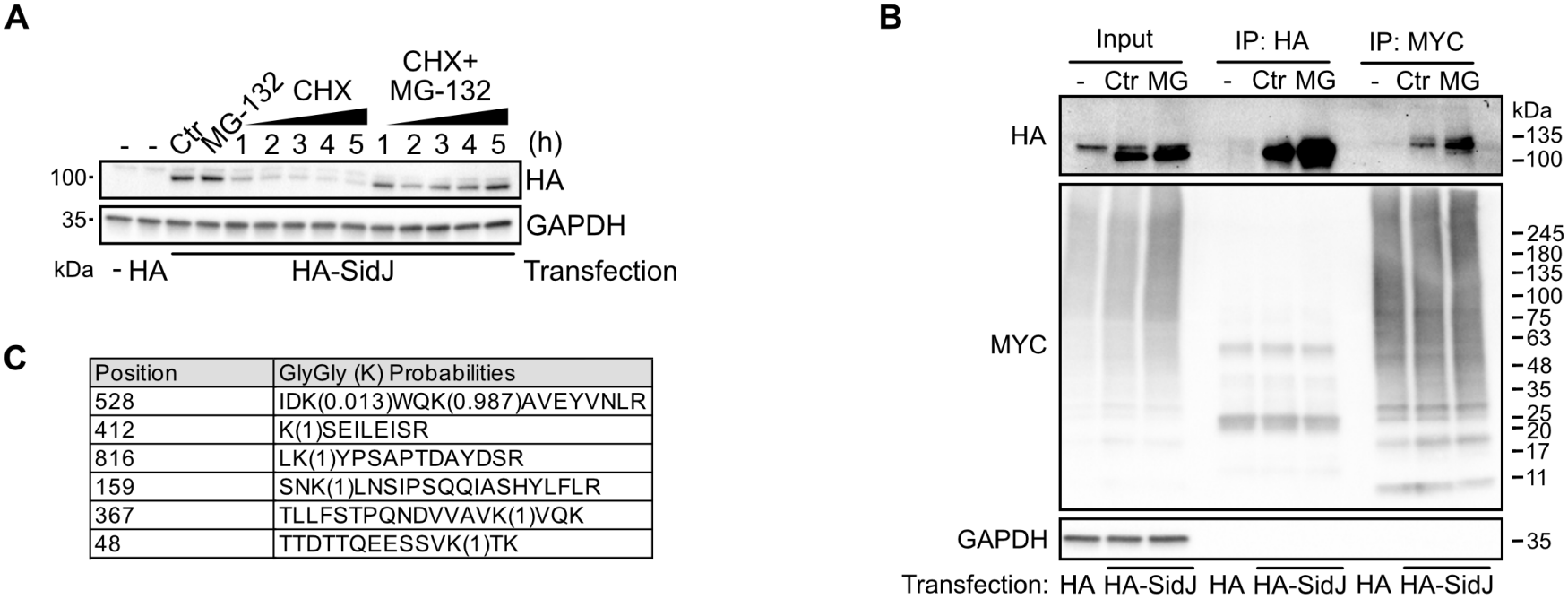
SidJ degradation and ubiquitination upon overexpression in host cells. (A) WB analysis of lysates of HEK293T cells transiently overexpressing HA-SidJ and treated with either CHX (200 µM) alone or in combination with MG-132 (10 µM) for 5 hours. Membranes were probed with the indicated antibodies. (B) WB analysis of Myc or HA immunoprecipitation of lysates from HEK293T cells transiently overexpressing HA-SidJ and Myc-ubiquitin and treated with either DMSO (Ctr) or MG-132 (10 µM) for 6 hours. Membranes were probed with the indicated antibodies. (C) Position of ubiquitinated lysines identified in published mass spectrometry data^15^.

**Supplementary Figure 3.**
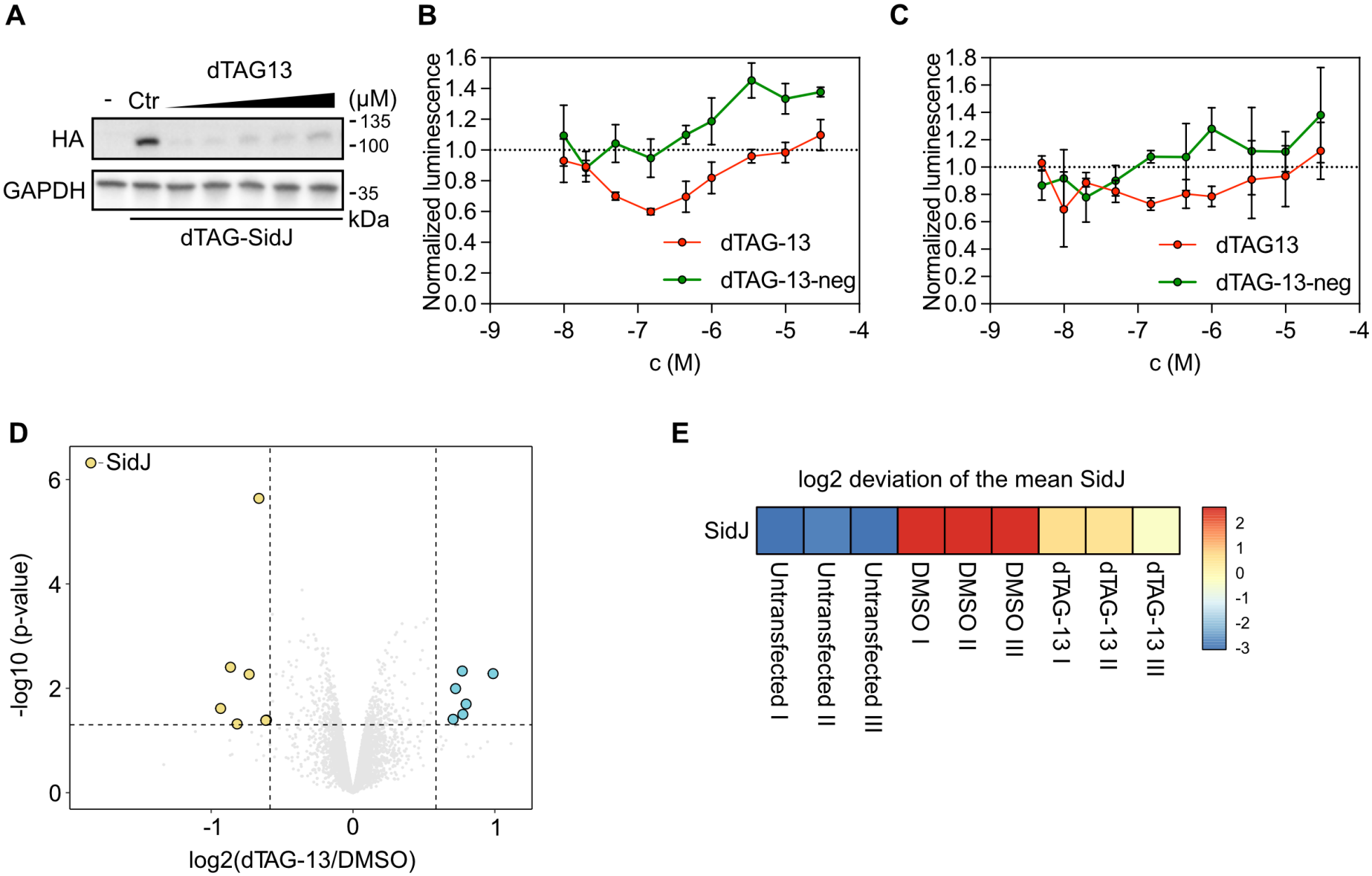
dTAG-SidJ is degraded by dTAG-13 upon overexpression in host cells. (A) WB analysis of lysates from HEK293T cells transiently overexpressing dTAG-SidJ and treated with serial dilutions of dTAG-13 (0.12, 0.37, 1.1, 3.3 and 10 µM) for 24 hours. Membranes were probed with the indicated antibodies. (B) HiBiT assay of doxycycline-inducible stable THP-1 cells expressing HiBiT-dTAG-SidJ treated with 3-fold dilutions of dTAG-13 or dTAG-13-neg for 6 hours (*n* = 2). (C) HiBiT assay of doxycycline-inducible stable macrophages expressing HiBiT-dTAG-SidJ treated with 3-fold dilutions of dTAG-13 or dTAG-13-neg for 6 hours (*n* = 2). (D) Volcano plot representing whole-cell proteomics data from HEK293T transiently overexpressing dTAG-SidJ treated with either DMSO or dTAG-13 (0.5 µM) for 6 hours (*n* = 3). (E) Heatmap showing SidJ deviation of the mean among the different replicates from the whole-cell proteomics experiment.

**Supplementary Figure 4.**
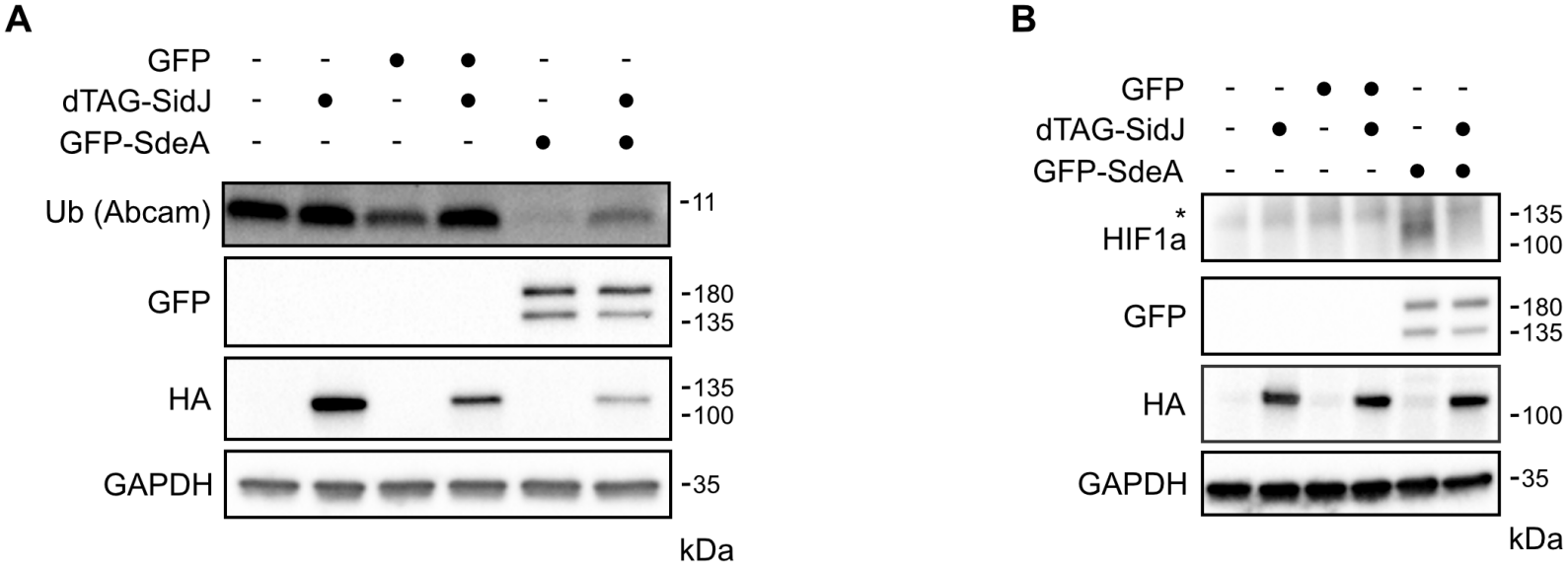
dTAG-SidJ retains its catalytic activity. (A) WB analysis of HEK293T cells transiently overexpressing dTAG-SidJ, GFP or GFP-SdeA for 24 hours. Membranes were probed with anti-ubiquitin (Abcam), anti-GFP, anti-HA and anti-GAPDH antibodies. * = unspecific band. (B) WB analysis of HEK293T cells transiently overexpressing dTAG-SidJ, GFP or GFP-SdeA for 24 hours. Membranes were probed with the following antibodies: anti-HIF1-alpha, anti-GFP, anti-HA and anti-GAPDH.

**Supplementary Figure 5.**
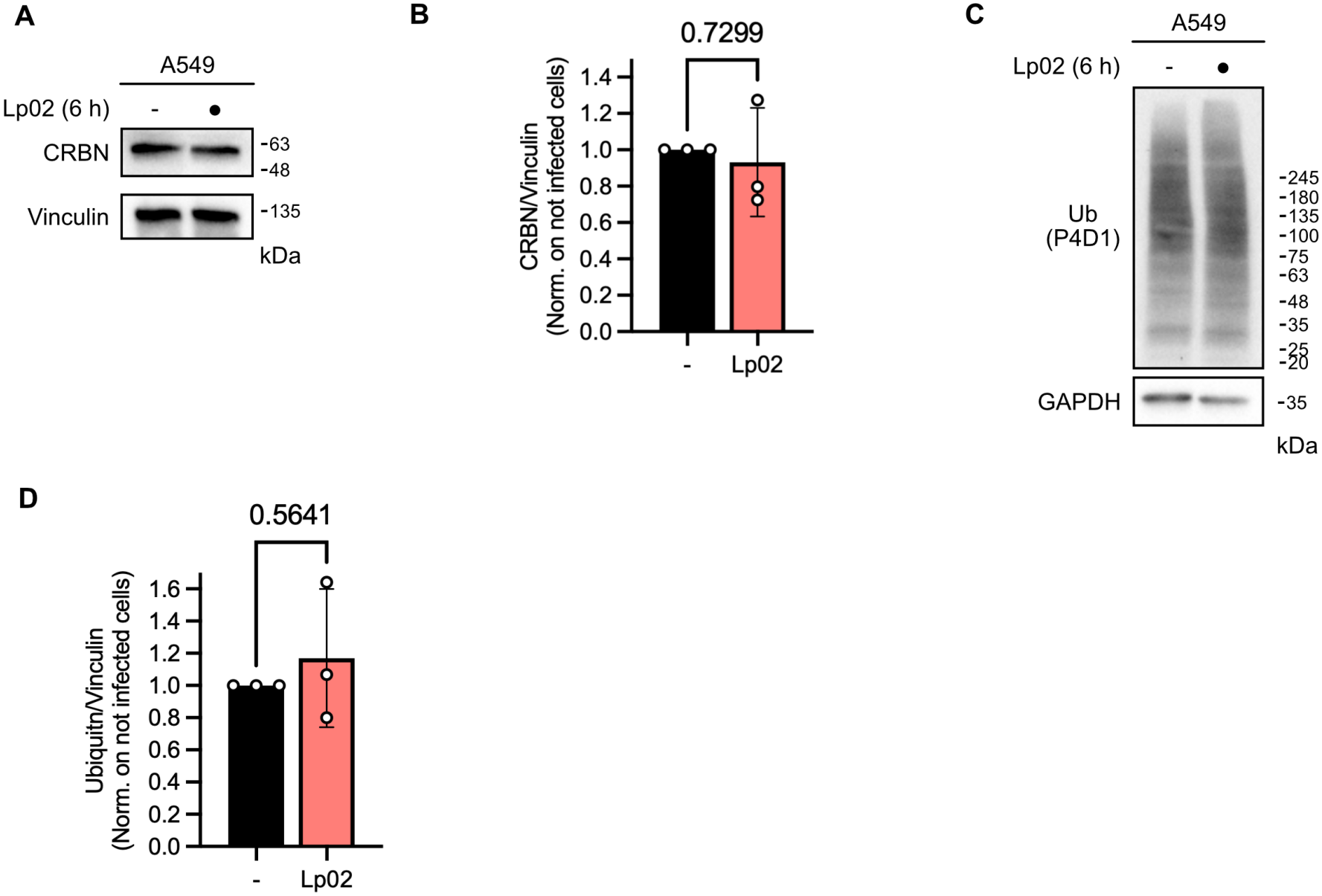
CRBN is expressed during *L. pneumophila* infection. (A) WB of lysates from A549 cells uninfected or infected with Lp02 for 6 hours. Membranes were probed with anti-vinculin and anti-CRBN antibodies. (B) Quantification of the WB experiment in panel A. Data are presented as the mean with error bars indicating the SD. Statistical analysis was performed using a Student’s *t*-test (*n* = 3). (C) WB of lysates from A549 cells uninfected or infected with Lp02 for 6 hours. Membranes were probed with anti-vinculin and anti-ubiquitin (P4D1) antibodies. (D) Quantification of the WB experiment in panel C. Data are presented as the mean with error bars indicating the SD. Statistical analysis was performed using a Student’s *t*-test (*n* = 3).

**Supplementary Figure 6.**
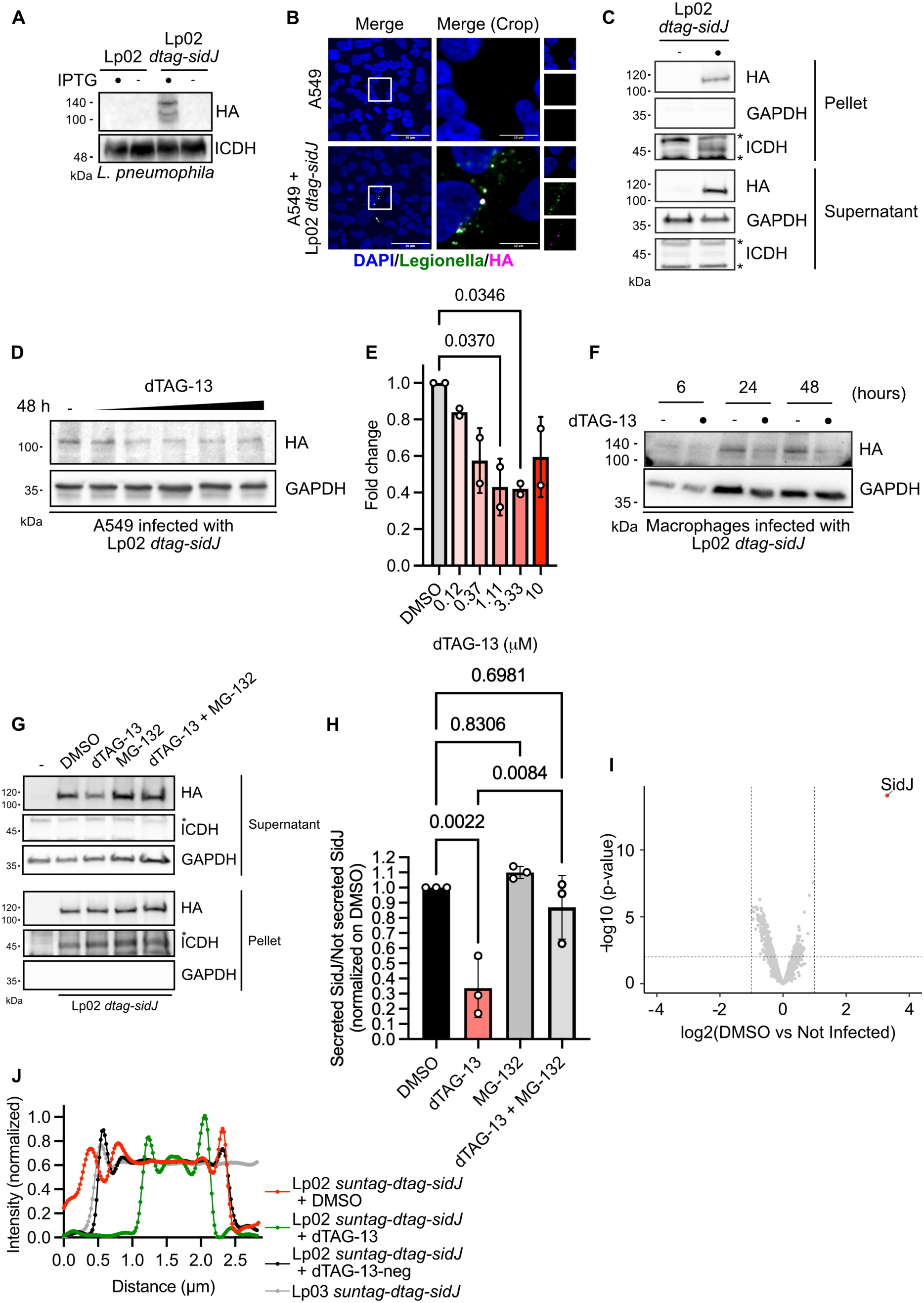
dTAG-SidJ is degraded within the host cytoplasm. (A) WB analysis of lysates from Lp02 and Lp02 *dtag-sidJ* treated with or without IPTG. Membranes were incubated with anti-HA and anti-ICDH antibodies. (B) Representative images of immunofluorescence of A549 cells uninfected and infected with Lp02 *dtag-sidJ*. Fixed cells were probed with anti-*Legionella* antibody (green), anti-HA antibody (magenta) and DAPI (blue). Scale bars: 50 µm for the uncropped picture and 10 µm for the cropped picture. (C) WB analysis of saponin extraction assay of HEK293T cells transiently overexpressing CD32 and infected with Lp02 *dtag-sidJ* (MOI of 20) for 6 hours. Membranes were probed with the indicated antibodies. Supernatant contains the secreted proteins and host cytoplasm; Pellet contains LCVs. * = unspecific signal (D) WB analysis of lysates from A549 cells infected with Lp02 *dtag-sidJ* (MOI of 1) and treated with DMSO or serial dilutions of dTAG-13 (0.12, 0.37, 1.1, 3.3 and 10 µM) for 48 hours. Membranes were probed with anti-HA and anti-GAPDH antibodies. (E) Quantification of the WB in panel D. Data are presented as the mean with error bars indicating the SD. Statistical analysis was performed using One-way ANOVA (*n* = 2). (F) WB analysis of a whole cell lysate of macrophages infected with Lp02 *dtag-sidJ* (MOI of 1) and treated with DMSO or serial dilutions of dTAG-13 (1 µM) for 6, 24 and 48 hours. Membranes were probed with anti-HA and anti-GAPDH antibodies. (G) WB analysis of a whole cell lysate of HEK293T transiently overexpressing CD32 and infected with Lp02 *dtag-sidJ* (MOI of 20) and treated with DMSO, dTAG-13 (1 µM), MG-132 (10 µM) or dTAG-13 (1 µM) + MG-132 (10 µM) for 6 hours. Membranes were probed with indicated antibodies. (H) Quantification of the WB in panel G. Data are presented as the mean with error bars indicating the SD. Statistical analysis was performed using One-way ANOVA (*n* = 3). (I) Volcano plot from the proteomics analysis of the saponin extracted protein from HEK293T cells transiently overexpressing CD32 and uninfected or infected with Lp02 *dtag-sidJ* (MOI of 20) and treated with DMSO (*n* = 3) (J) Quantification of the intensity of the anti-*Legionella* antibody signal from lines in Fig. 3G. Intensity was normalized to the maximum value across the four datasets.

**Supplementary Figure 7.**
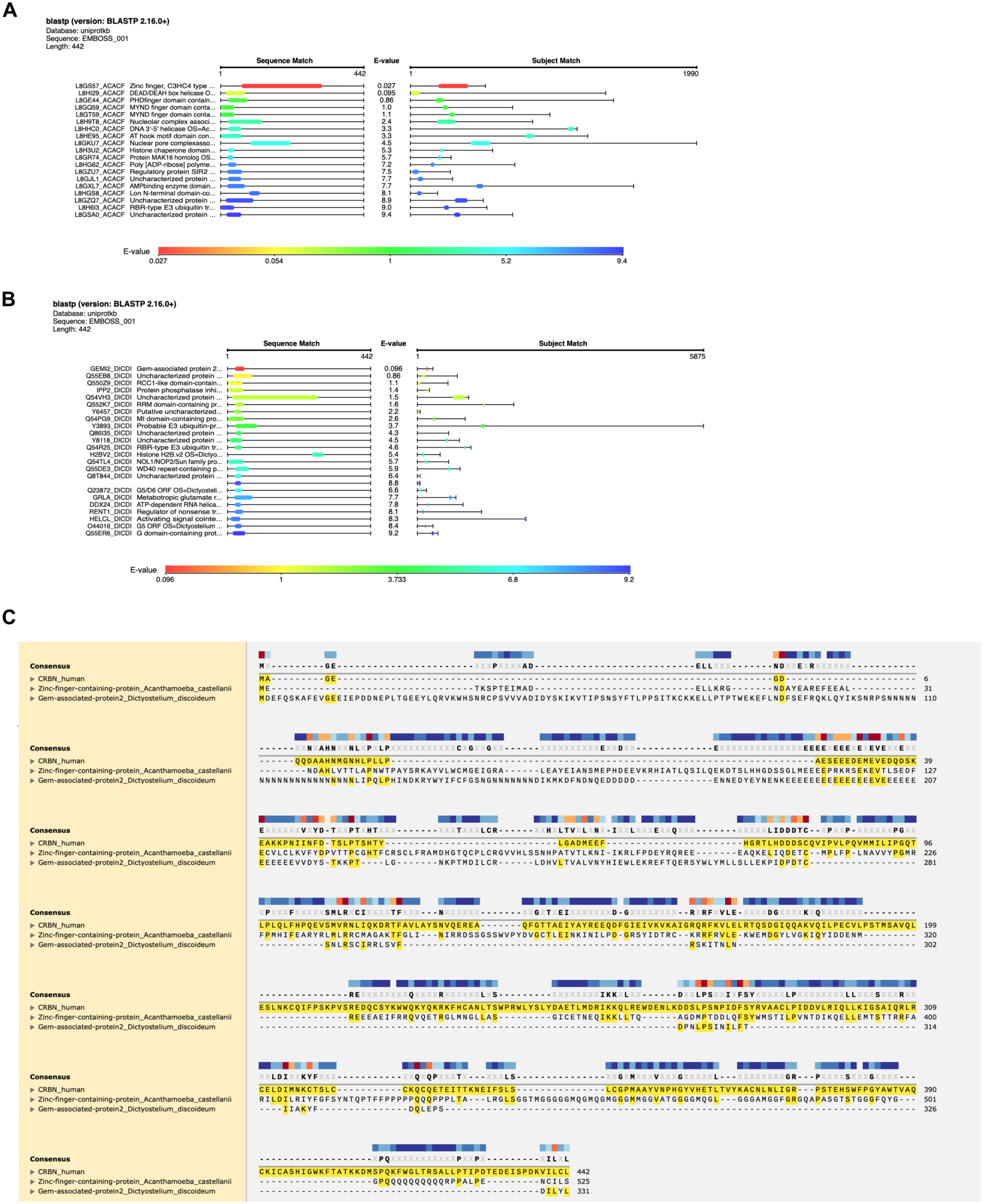
CRBN is not conserved in *L. pneumophila* natural hosts. (A) BLASTp search to find CRBN orthologs in *A. castellanii*. (B) BLASTp search to find CRBN orthologs in *D. discoideum*. (C) Sequence alignment between human CRBN and the top hits from the BLASTp search in *A. castellanii* and *D. discoideum*. Yellow boxes indicate matching amino acids with human CRBN. Colored blocks shows sequence conservation ranging from low (dark blue) to high (dark red). The consensus threshold was set to 50 % meaning that at least 2 sequences should contain the respective amino acid to be highlighted. “X” indicates no overlap between at least 2 sequences, meaning no consensus was found. The symbol “-“ indicates a predicted gap by MAFFT.

**Supplementary Figure 8.**
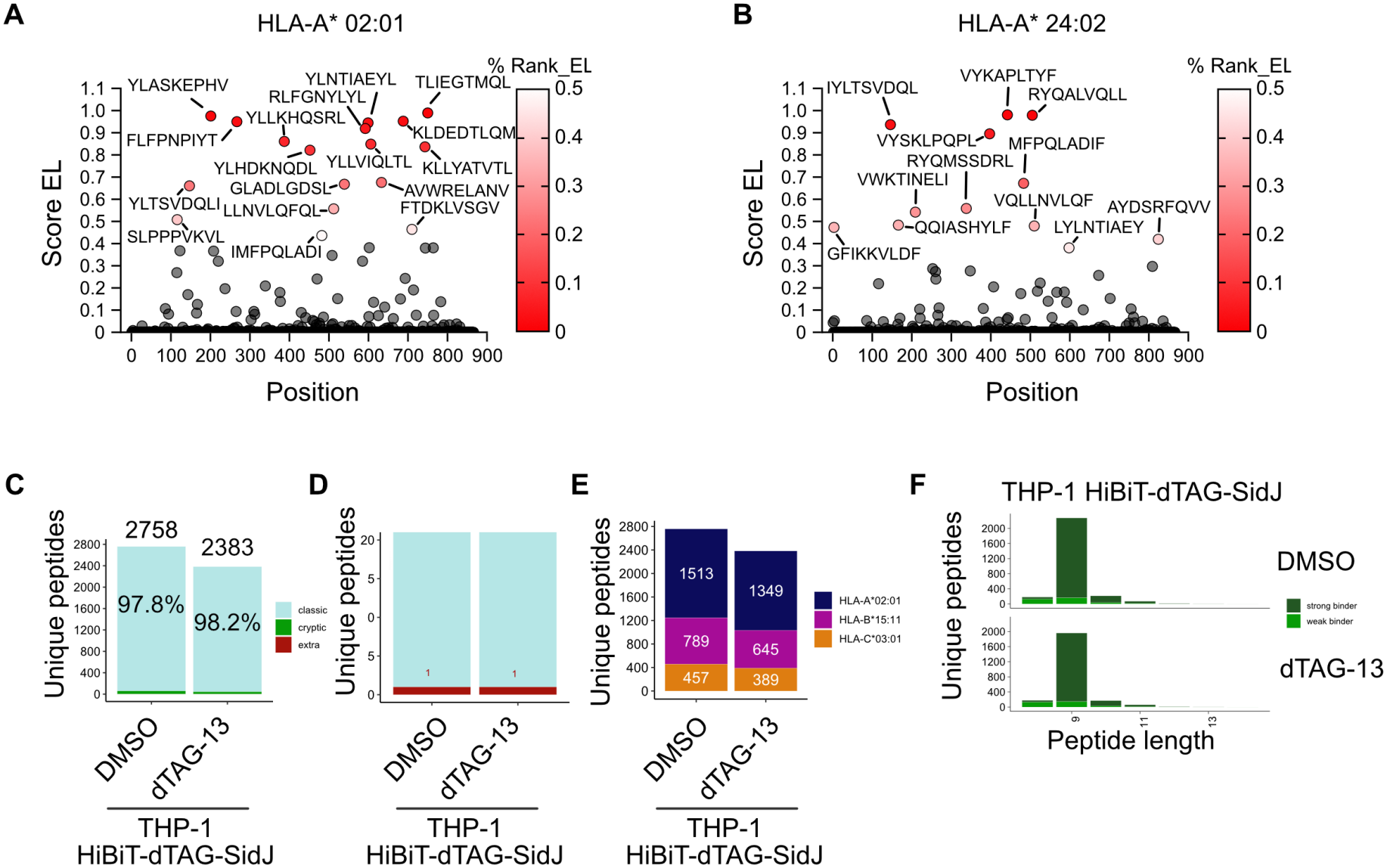
Qualitative immunopeptidomics showed HLA-mediated presentation of a SidJ peptide. (A) and (B) are NetMHCpan predictions of SidJ peptides loading onto HLA-A*02:01 and HLA-A*24:02, respectively. (C) Number of unique peptides detected in the qualitative immunopeptidomics experiment of doxycycline-inducible stable THP-1 cells expressing HiBiT-dTAG-SidJ treated with either DMSO or dTAG-13. (D) Zoom in on the panel (B) to show the extra peptide identified. (E) Bar plot showing the number of unique peptides predicted to be presented by HLA-A*02:01, HLA-B*15:11 and HLA-C*03:01 in doxycycline-inducible stable THP-1 cells expressing HiBiT-dTAG-SidJ treated withDMSO or dTAG-13. (F) Plots showing the length of the identified unique peptides divided in strong and weak binders.

**Supplementary Figure 9.**
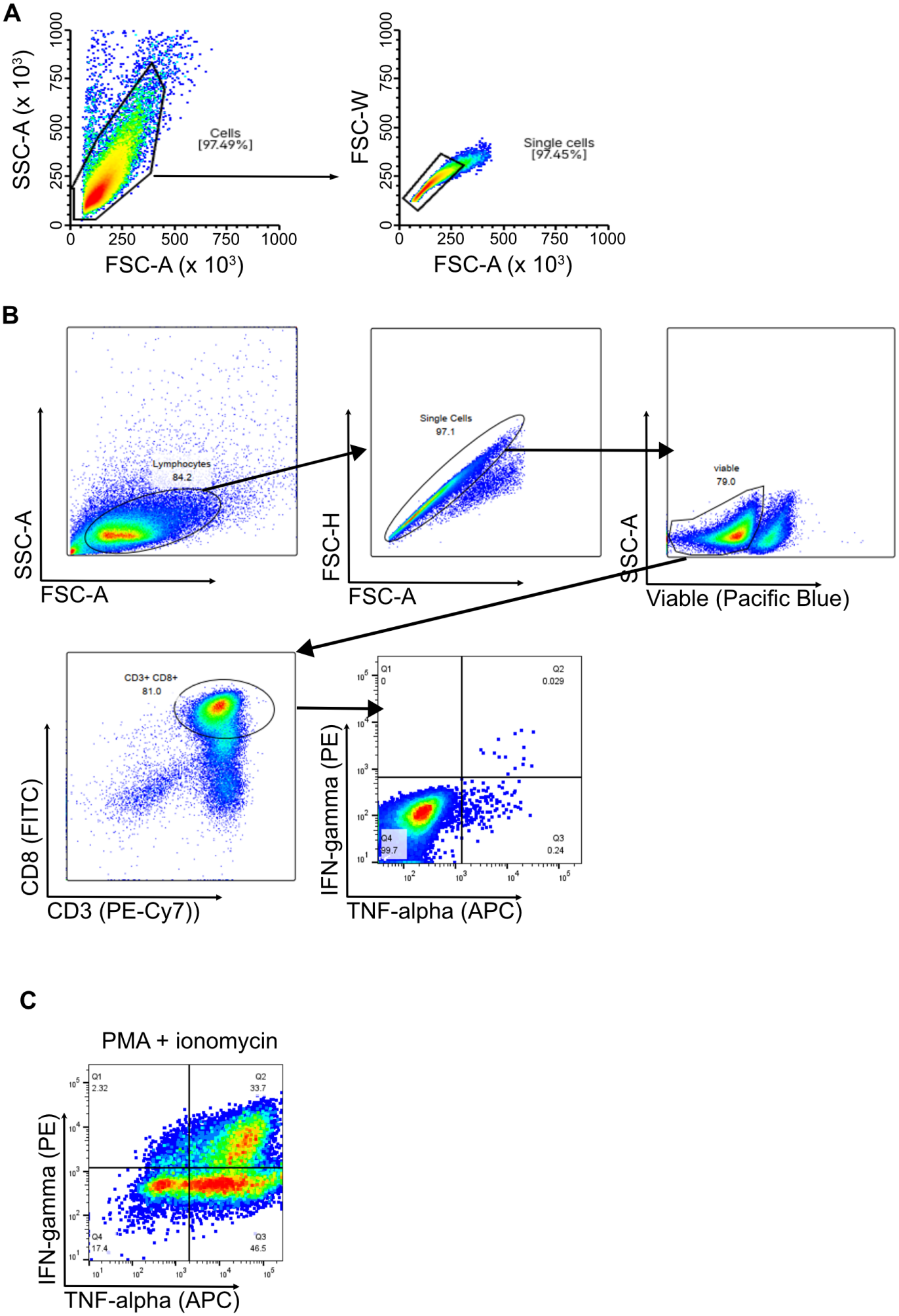
Flow cytometry gating strategy for the study of HLA expression and *in vitro* priming assay. (A) Gating strategy for the analysis of HLA-A, B, C expression in doxycycline-inducible stable THP-1 cells expressing HiBiT-dTAG-SidJ treated with either DMSO or 450 nM dTAG-13 for 6, 12 and 24 hours (see Fig. 5C). Here the samples treated with DMSO at 6 hours and not stained with the anti-HLA antibody is used as an example for the gating strategy that applies for all the other samples. Cells were identified based on their forward scatter area (FSC-A) versus side scatter area (SSC-A). Single cells were identified based on their FSC-A versus FSC-width (W). HLA-A, B, C (APC) exposure on the plasma membrane was evaluated within the single cells gate. (B) Gating strategy for the *in vitro* priming assay showed in Fig. 5D. Here it is shown the first replicate of the sample stimulated with the TLIEGTMQL SidJ peptide. Lymphocytes were first identified based on their FSC-A and SSC-A properties. Subsequently, cell doublets were excluded by gating on single cells using FSC-A versus FSC-height (FSC-H). Viable cells were then selected by excluding dead cells based on viability dye exclusion (Pacific blue). Within the viable single-cell population, CD3^+^ (PE-Cy7) and CD8^+^ (FITC) T cells were gated, and the frequency of cytokine-producing cells was determined by assessing the proportion of CD3^+^ CD8^+^ T cells double-positive for TNF-alpha (APC) and IFN-gamma (PE) following restimulation. (C) Flow cytometry plot showing an additional positive control for the *in vitro* priming assay in Fig. 5D. CD3^+^ CD8^+^ T cells from a healthy donor were stimulated with PMA and ionomycin and then stained for IFN-gamma and TNF-alpha (refer to Fig. 5D for the unstimulated DMSO control).

## Bibliography

1. Lewis, K. (2020). The Science of Antibiotic Discovery. Cell 181, 29–45. 10.1016/j.cell.2020.02.056.

2. Morreale, F.E., Kleine, S., Leodolter, J., Junker, S., Hoi, D.M., Ovchinnikov, S., Okun, A., Kley, J., Kurzbauer, R., Junk, L., et al. (2022). BacPROTACs mediate targeted protein degradation in bacteria. Cell 185, 2338–2353.e18. 10.1016/j.cell.2022.05.009.

3. Hoi, D.M., Junker, S., Junk, L., Schwechel, K., Fischel, K., Podlesainski, D., Hawkins, P.M.E., van Geelen, L., Kaschani, F., Leodolter, J., et al. (2023). Clp-targeting BacPROTACs impair mycobacterial proteostasis and survival. Cell 186, 2176–2192.e22. 10.1016/j.cell.2023.04.009.

4. Sakamoto, K.M., Kim, K.B., Kumagai, A., Mercurio, F., Crews, C.M., and Deshaies, R.J. (2001). Protacs: Chimeric molecules that target proteins to the Skp1-Cullin-F box complex for ubiquitination and degradation. Proc. Natl. Acad. Sci. U. S. A. 98, 8554– 8559. 10.1073/pnas.141230798.

5. Bondeson, D.P., Mares, A., Smith, I.E.D., Ko, E., Campos, S., Miah, A.H., Mulholland, K.E., Routly, N., Buckley, D.L., Gustafson, J.L., et al. (2015). Catalytic in vivo protein knockdown by small-molecule PROTACs. Nat. Chem. Biol. 11, 611–617. 10.1038/ncheMbio.1858.

6. Winter, G.E., Buckley, D.L., Paulk, J., Roberts, J.M., Souza, A., Dhe-Paganon, S., and Bradner, J.E. (2015). Phthalimide conjugation as a strategy for in vivo target protein degradation. Science 348, 1376–1381. 10.1126/science.aab1433.

7. Mak, H., and Thurston, T.L.M. (2021). Interesting Biochemistries in the Structure and Function of Bacterial Effectors. Front. Cell. Infect. Microbiol. 11, 608860. 10.3389/fcimb.2021.608860.

8. Mattoo, S., Lee, Y.M., and Dixon, J.E. (2007). Interactions of bacterial effector proteins with host proteins. Curr. Opin. Immunol. 19, 392–401. 10.1016/j.coi.2007.06.005.

9. Hubber, A., and Roy, C.R. (2010). Modulation of host cell function by Legionella pneumophila type IV effectors. Annu. Rev. Cell Dev. Biol. 26, 261–283. 10.1146/annurev-cellbio-100109-104034.

10. Lifshitz, Z., Burstein, D., Peeri, M., Zusman, T., Schwartz, K., Shuman, H.A., Pupko, T., and Segal, G. (2013). Computational modeling and experimental validation of the Legionella and Coxiella virulence-related type-IVB secretion signal. Proc. Natl. Acad. Sci. U. S. A. 110, E707–E715. 10.1073/pnas.1215278110.

11. Jeong, K.C., Sexton, J.A., and Vogel, J.P. (2015). Spatiotemporal Regulation of a Legionella pneumophila T4SS Substrate by the Metaeffector SidJ. PLoS Pathog. 11, e1004695. 10.1371/journal.ppat.1004695.

12. Liu, Y., and Luo, Z.Q. (2007). The Legionella pneumophila effector SidJ is required for efficient recruitment of endoplasmic reticulum proteins to the bacterial phagosome. Infect. Immun. 75, 592–603. 10.1128/IAI.01278-06.

13. Fu, J., Li, S., Guan, H., Li, C., Zhao, Y.B., Chen, T.T., Xian, W., Zhang, Z., Liu, Y., Guan, Q., et al. (2024). Legionella maintains host cell ubiquitin homeostasis by effectors with unique catalytic mechanisms. Nat. Commun. 15, 5953. 10.1038/s41467-024-50311-2.

14. Adams, M., Sharma, R., Colby, T., Weis, F., Matic, I., and Bhogaraju, S. (2021). Structural basis for protein glutamylation by the Legionella pseudokinase SidJ. Nat. Commun. 12, 6174. 10.1038/s41467-021-26429-y.

15. Bhogaraju, S., Bonn, F., Mukherjee, R., Adams, M., Pfleiderer, M.M., Galej, W.P., Matkovic, V., Lopez-Mosqueda, J., Kalayil, S., Shin, D., et al. (2019). Inhibition of bacterial ubiquitin ligases by SidJ–calmodulin catalysed glutamylation. Nature 572, 382–386. 10.1038/s41586-019-1440-8.

16. Osinski, A., Black, M.H., Pawłowski, K., Chen, Z., Li, Y., and Tagliabracci, V.S. (2021). Structural and mechanistic basis for protein glutamylation by the kinase fold. Mol. Cell 81, 4527–4539.e8. 10.1016/j.molcel.2021.08.007.

17. Black, M.H., Osinski, A., Gradowski, M., Servage, K.A., Pawłowski, K., Tomchick, D.R., and Tagliabracci, V.S. (2019). Bacterial pseudokinase catalyzes protein polyglutamylation to inhibit the SidE-family ubiquitin ligases. Science 364, 787–792. 10.1126/science.aaw7446.

18. Gan, N., Zhen, X., Liu, Y., Xu, X., He, C., Qiu, J., Liu, Y., Fujimoto, G.M., Nakayasu, E.S., Zhou, B., et al. (2019). Regulation of phosphoribosyl ubiquitination by a calmodulin-dependent glutamylase. Nature 572, 387–391. 10.1038/s41586-019-1439-1.

19. Sulpizio, A., Minelli, M.E., Wan, M., Burrowes, P.D., Wu, X., Sanford, E.J., Shin, J.-H., Williams, B.C., Goldberg, M.L., Smolka, M.B., et al. (2019). Protein polyglutamylation catalyzed by the bacterial calmodulin-dependent pseudokinase SidJ. Elife 8, e51162. 10.7554/eLife.51162.

20. Copenhaver, A.M., Casson, C.N., Nguyen, H.T., Fung, T.C., Duda, M.M., Roy, C.R., and Shin, S. (2014). Alveolar Macrophages and Neutrophils Are the Primary Reservoirs for Legionella pneumophila and Mediate Cytosolic Surveillance of Type IV Secretion. Infect. Immun. 82, 4325–4336. 10.1128/IAI.01891-14.

21. Takemura, H., Yamamoto, H., Kunishima, H., Ikejima, H., Hara, T., Kanemitsu, K., Terakubo, S., Shoji, Y., Kaku, M., and Shimada, M. (2000). Evaluation of a human monocytic cell line THP-1 model for assay of the intracellular activities of antimicrobial agents against Legionella pneumophila. Journal of Antimicrobial Chemotherapy 46, 589–594. 10.1093/JAC/46.4.589.

22. Harding, C.R., Schroeder, G.N., Reynolds, S., Kosta, A., Collins, J.W., Mousnier, A., and Frankel, G. (2012). Legionella pneumophila pathogenesis in the Galleria mellonella infection model. Infect. Immun. 80, 2780–2790. 10.1128/IAI.00510-12.

23. Sousa, P.S., Silva, I.N., Moreira, L.M., Veríssimo, A., and Costa, J. (2018). Differences in Virulence Between Legionella pneumophila Isolates From Human and Non-human Sources Determined in Galleria mellonella Infection Model. Front. Cell. Infect. Microbiol. 8, 97. 10.3389/fcimb.2018.00097.

24. Harding, C.R., Schroeder, G.N., Collins, J.W., and Frankel, G. (2013). Use of Galleria mellonella as a model organism to study Legionella pneumophila infection. J. Vis. Exp. 81, e50964. 10.3791/50964.

25. Kubitz, L., Bitsch, S., Zhao, X., Schmitt, K., Deweid, L., Roehrig, A., Barazzone, E.C., Valerius, O., Kolmar, H., and Béthune, J. (2022). Engineering of ultraID, a compact and hyperactive enzyme for proximity-dependent biotinylation in living cells. Commun. Biol. 5, 657. 10.1038/s42003-022-03604-5.

26. Zhao, J., Zhai, B., Gygi, S.P., and Goldberg, A.L. (2015). mTOR inhibition activates overall protein degradation by the ubiquitin proteasome system as well as by autophagy. Proc. Natl. Acad. Sci. U. S. A. 112, 15790–15797. 10.1073/pnas.1521919112.

27. Zhang, W., Roy Burman, S.S., Chen, J., Donovan, K.A., Cao, Y., Shu, C., Zhang, B., Zeng, Z., Gu, S., Zhang, Y., et al. (2022). Machine Learning Modeling of Protein-intrinsic Features Predicts Tractability of Targeted Protein Degradation. Genomics Proteomics Bioinformatics 20, 882–898. 10.1016/j.gpb.2022.11.008.

28. Nabet, B., Roberts, J.M., Buckley, D.L., Paulk, J., Dastjerdi, S., Yang, A., Leggett, A.L., Erb, M.A., Lawlor, M.A., Souza, A., et al. (2018). The dTAG system for immediate and target-specific protein degradation. Nat. Chem. Biol. 14, 431–441. 10.1038/s41589-018-0021-8.

29. Bhogaraju, S., Kalayil, S., Liu, Y., Bonn, F., Colby, T., Matic, I., and Dikic, I. (2016). Phosphoribosylation of Ubiquitin Promotes Serine Ubiquitination and Impairs Conventional Ubiquitination. Cell 167, 1636–1649.e13. 10.1016/j.cell.2016.11.019.

30. Kotewicz, K.M., Ramabhadran, V., Sjoblom, N., Vogel, J.P., Haenssler, E., Zhang, M., Behringer, J., Scheck, R.A., and Isberg, R.R. (2017). A Single Legionella Effector Catalyzes a Multistep Ubiquitination Pathway to Rearrange Tubular Endoplasmic Reticulum for Replication. Cell Host Microbe 21, 169–181. 10.1016/j.chom.2016.12.007.

31. Kalayil, S., Bhogaraju, S., Bonn, F., Shin, D., Liu, Y., Gan, N., Basquin, J., Grumati, P., Luo, Z.Q., and Dikic, I. (2018). Insights into catalysis and function of phosphoribosyl-linked serine ubiquitination. Nature 557, 734–738. 10.1038/s41586-018-0145-8.

32. Price, C.T.D., Al-Quadan, T., Santic, M., Rosenshine, I., and Abu Kwaik, Y. (2011). Host proteasomal degradation generates amino acids essential for intracellular bacterial growth. Science 334, 1553–1557. 10.1126/science.1212868.

33. Bailey, H.J., Eisert, J., Kazi, R., Gerhartz, J., Pieńkowska, D.E., Dressel, I., Vollrath, J., Kondratov, I., Matviyuk, T., Tolmachova, N., et al. (2025). An engineered cereblon optimized for high-throughput screening and molecular glue discovery. Cell Chem. Biol. 32, 363–376.e10. 10.1016/j.chembiol.2024.11.002.

34. Kazi, R., Bailey, H.J., Gerhartz, J., Shah, V.J., Toker, B., Bein, J., Wild, P., Nowak, R.P., Mosler, T., and Dikic, I. (2026). ProxiCapture reveals context-dependent CRBN interactome landscape of molecular glue degraders. Disease and Therapeutics 2, 100004. 10.1016/j.dist.2026.100004.

35. Tanenbaum, M.E., Gilbert, L.A., Qi, L.S., Weissman, J.S., and Vale, R.D. (2014). A protein-tagging system for signal amplification in gene expression and fluorescence imaging. Cell 159, 635–646. 10.1016/j.cell.2014.09.039.

36. Hsieh, T.-S., Lopez, V.A., Black, M.H., Osinski, A., Pawłowski, K., Tomchick, D.R., Liou, J., and Tagliabracci, V.S. (2021). Dynamic remodeling of host membranes by self-organizing bacterial effectors. Science (1979). 372, 935–941. 10.1126/science.aay8118.

37. Lehman, S.S., Williamson, C.D., Tucholski, T., Ellis, N.A., Bouchard, S., Jarnik, M., Allen, M., Nita-Lazar, A., and Machner, M.P. (2024). The Legionella pneumophila effector DenR hijacks the host NRas proto-oncoprotein to downregulate MAPK signaling. Cell Rep. 43, 114033. 10.1016/j.celrep.2024.114033.

38. Reynisson, B., Alvarez, B., Paul, S., Peters, B., and Nielsen, M. (2020). NetMHCpan-4.1 and NetMHCIIpan-4.0: improved predictions of MHC antigen presentation by concurrent motif deconvolution and integration of MS MHC eluted ligand data. Nucleic Acids Res. 48, W449–W454. 10.1093/NAR/GKAA379.

39. Arrieta-Bolaños, E., Hernández-Zaragoza, D.I., and Barquera, R. (2023). An HLA map of the world: A comparison of HLA frequencies in 200 worldwide populations reveals diverse patterns for class I and class II. Front. Genet. 14, 866407. 10.3389/fgene.2023.866407.

40. Zhang, H., Guo, Y., Adhikari, B., Dudvarski-Stankovic, N., Wolf, E., and Rudel, T. (2026). Minute-scale control of ubiquitin-mediated degradation reveals dynamics of bacterial secreted effector-functions. Nat. Commun. 17, 4420. 10.1038/s41467-026-73213-x.

41. Fallone, C.A., Chiba, N., van Zanten, S.V., Fischbach, L., Gisbert, J.P., Hunt, R.H., Jones, N.L., Render, C., Leontiadis, G.I., Moayyedi, P., et al. (2016). The Toronto Consensus for the Treatment of Helicobacter pylori Infection in Adults. Gastroenterology 151, 51–69.e14. 10.1053/j.gastro.2016.04.006.

42. Nahid, P., Dorman, S.E., Alipanah, N., Barry, P.M., Brozek, J.L., Cattamanchi, A., Chaisson, L.H., Chaisson, R.E., Daley, C.L., Grzemska, M., et al. (2016). Official American Thoracic Society/Centers for Disease Control and Prevention/Infectious Diseases Society of America Clinical Practice Guidelines: Treatment of Drug-Susceptible Tuberculosis. Clinical Infectious Diseases 63, e147–e195. 10.1093/cid/ciw376.

43. Woodhead, M., Blasi, F., Ewig, S., Garau, J., Huchon, G., Ieven, M., Ortqvist, A., Schaberg, T., Torres, A., van der Heijden, G., et al. (2011). Guidelines for the management of adult lower respiratory tract infections -Full version. Clinical Microbiology and Infection 17, E1–E59. 10.1111/j.1469-0691.2011.03672.x.

44. Metlay, J.P., Waterer, G.W., Long, A.C., Anzueto, A., Brozek, J., Crothers, K., Cooley, L.A., Dean, N.C., Fine, M.J., Flanders, S.A., et al. (2019). Diagnosis and treatment of adults with community-acquired pneumonia. An Official Clinical Practice Guideline of the American Thoracic Society and Infectious Diseases Society of America. Am. J. Respir. Crit. Care Med. 200, E45–E67. 10.1164/rccm.201908-1581ST.

45. Park, J.M., Ghosh, S., and O’Connor, T.J. (2020). Combinatorial selection in amoebal hosts drives the evolution of the human pathogen Legionella pneumophila. Nat. Microbiol. 5, 599–609. 10.1038/s41564-019-0663-7.

46. Dutta, A., Cristiani, A., Nikte, S. V., Eisert, J., Matthess, Y., Markusic, B., Tudose, C., Becht, C., Cetin, R., Shah, V.J., et al. (2025). Multi-scale classification decodes the complexity of the human E3 ligome. Nat. Commun. 16, 11382. 10.1038/s41467-025-67450-9.

47. Kannt, A., and Đikić, I. (2021). Expanding the arsenal of E3 ubiquitin ligases for proximity-induced protein degradation. Cell Chem. Biol. 28, 1014–1031. 10.1016/J.CHEMBIOL.2021.04.007.

48. Lai, A.C., and Crews, C.M. (2017). Induced protein degradation: an emerging drug discovery paradigm. Nat. Rev. Drug Discov. 16, 101–114. 10.1038/nrd.2016.211.

49. Jensen, S.M., Potts, G.K., Ready, D.B., and Patterson, M.J. (2018). Specific MHC-I Peptides Are Induced Using PROTACs. Front. Immunol. 9, 2697. 10.3389/fimmu.2018.02697.

50. Moser, S.C., Voerman, J.S.A., Buckley, D.L., Winter, G.E., and Schliehe, C. (2017). Acute Pharmacologic Degradation of a Stable Antigen Enhances Its Direct Presentation on MHC Class I Molecules. Front. Immunol. 8, 1920. 10.3389/fimmu.2017.01920.

51. Neumeister, B., Faigle, M., Spitznagel, D., Mainka, A., Ograbek, A., Wieland, H., Mannowetz, N., and Rammensee, H.-G. (2005). Legionella pneumophila down-regulates MHC class I expression of human monocytic host cells and thereby inhibits T cell activation. Cell. Mol. Life Sci. 62, 578–588. 10.1007/s00018-005-4518-4.

52. Susa, M., Ticac, B., Rukavina, T., Doric, M., and Marre, R. (1998). Legionella pneumophila infection in intratracheally inoculated T cell-depleted or -nondepleted A/J mice. Journal of immunology 160, 316–321. 10.4049/jimmunol.160.1.316.

53. Weeratna, R., Stamler, D.A., Edelstein, P.H., Ripley, M., Marrie, T., Hoskin, D., and Hoffman, P.S. (1994). Human and guinea pig immune responses to Legionella pneumophila protein antigens OmpS and Hsp60. Infect. Immun. 62, 3454–3462. 10.1128/iai.62.8.3454-3462.1994.

54. Blander, S.J., and Horwitz, M.A. (1991). Vaccination with the major secretory protein of Legionella induces humoral and cell-mediated immune responses and protective immunity across different serogroups of Legionella pneumophila and different species of Legionella. Journal of immunology 147, 285–291. 10.4049/jimmunol.147.1.285.

55. Blander, S.J., and Horwitz, M.A. (1989). Vaccination with the major secretory protein of Legionella pneumophila induces cell-mediated and protective immunity in a guinea pig model of Legionnaires’ disease. J. Exp. Med. 169, 691–705. 10.1084/jem.169.3.691.

56. Blander, S.J., Breiman, R.F., and Horwitz, M.A. (1989). A live avirulent mutant Legionella pneumophila vaccine induces protective immunity against lethal aerosol challenge. J. Clin. Invest. 83, 810–815. 10.1172/JCI113962.

57. Horwitz, M.A. (1983). Cell-mediated immunity in Legionnaires’ disease. J. Clin. Invest. 71, 1686–1697. 10.1172/jci110923.

58. Newton, H.J., Ang, D.K.Y., van Driel, I.R., and Hartland, E.L. (2010). Molecular pathogenesis of infections caused by Legionella pneumophila. Clin. Microbiol. Rev. 23, 274–298. 10.1128/CMR.00052-09.

59. Kikuchi, T., Andarini, S., Xin, H., Gomi, K., Tokue, Y., Saijo, Y., Honjo, T., Watanabe, A., and Nukiwa, T. (2005). Involvement of fractalkine/CX3CL1 expression by dendritic cells in the enhancement of host immunity against Legionella pneumophila. Infect. Immun. 73, 5350–5357. 10.1128/IAI.73.9.5350-5357.2005.

60. Liu, X., and Shin, S. (2019). Viewing Legionella pneumophila Pathogenesis through an Immunological Lens. J. Mol. Biol. 431, 4321–4344. 10.1016/j.jmb.2019.07.028.

61. Si, L., Shen, Q., Li, J., Chen, L., Shen, J., Xiao, X., Bai, H., Feng, T., Ye, A.Y., Li, L., et al. (2022). Generation of a live attenuated influenza A vaccine by proteolysis targeting. Nat. Biotechnol. 40, 1370–1377. 10.1038/s41587-022-01381-4.

62. Zhang, C., Hou, J., Li, Z., Shen, Q., Bai, H., Chen, L., Shen, J., Wang, P., Su, Y., Li, J., et al. (2025). PROTAR Vaccine 2.0 generates influenza vaccines by degrading multiple viral proteins. Nat. Chem. Biol. 21, 1330–1340. 10.1038/s41589-024-01813-z.

63. Shen, J., Li, J., Shen, Q., Hou, J., Zhang, C., Bai, H., Ai, X., Su, Y., Wang, Z., Zhang, Y., et al. (2025). Proteolysis-targeting influenza vaccine strains induce broad-spectrum immunity and in vivo protection. Nat. Microbiol. 10, 431–447. 10.1038/s41564-024-01908-2.

64. Berger, K.H., and Isberg, R.R. (1993). Two distinct defects in intracellular growth complemented by a single genetic locus in Legionella pneumophila. Mol. Microbiol. 7, 7–19. 10.1111/j.1365-2958.1993.tb01092.x.

65. Xu, L., Shen, X., Bryan, A., Banga, S., Swanson, M.S., and Luo, Z.Q. (2010). Inhibition of host vacuolar H+-ATPase activity by a Legionella pneumophila effector. PLoS Pathog. 6, e1000822. 10.1371/journal.ppat.1000822.

66. Shin, D., Mukherjee, R., Liu, Y., Gonzalez, A., Bonn, F., Liu, Y., Rogov, V. V., Heinz, M., Stolz, A., Hummer, G., et al. (2020). Regulation of Phosphoribosyl-Linked Serine Ubiquitination by Deubiquitinases DupA and DupB. Mol. Cell 77, 164–179.e6. 10.1016/j.molcel.2019.10.019.

67. Hilbi, H., Segal, G., and Shuman, H.A. (2001). Icm/Dot-dependent upregulation of phagocytosis by Legionella pneumophila. Mol. Microbiol. 42, 603–617. 10.1046/j.1365-2958.2001.02645.x.

68. Wessel, D., and Fluegge, U.I. (1984). A Method for the Quantitative Recovery of Protein in Dilute Solution in the Presence of Detergents and Lipids. Anal. Biochem. 138, 141–143. 10.1016/0003-2697(84)90782-6.

69. McAlister, G.C., Nusinow, D.P., Jedrychowski, M.P., Wühr, M., Huttlin, E.L., Erickson, B.K., Rad, R., Haas, W., and Gygi, S.P. (2014). MultiNotch MS3 enables accurate, sensitive, and multiplexed detection of differential expression across cancer cell line proteomes. Anal. Chem. 86, 7150–7158. 10.1021/ac502040v.

70. Tyanova, S., Temu, T., and Cox, J. (2016). The MaxQuant computational platform for mass spectrometry-based shotgun proteomics. Nat. Protoc. 11, 2301–2319. 10.1038/nprot.2016.136.

71. Cox, J., Neuhauser, N., Michalski, A., Scheltema, R.A., Olsen, J. V., and Mann, M. (2011). Andromeda: A peptide search engine integrated into the MaxQuant environment. J. Proteome Res. 10, 1794–1805. 10.1021/pr101065j.

72. Elias, J.E., and Gygi, S.P. (2007). Target-decoy search strategy for increased confidence in large-scale protein identifications by mass spectrometry. Nat. Methods 4, 207–214. 10.1038/nmeth1019.

73. Kong, A.T., Leprevost, F. V, Avtonomov, D.M., Mellacheruvu, D., and Nesvizhskii, A.I. (2017). MSFragger: ultrafast and comprehensive peptide identification in mass spectrometry-based proteomics. Nat. Methods 14, 513–520. 10.1038/nmeth.4256.

74. da Veiga Leprevost, F., Haynes, S.E., Avtonomov, D.M., Chang, H.-Y., Shanmugam, A.K., Mellacheruvu, D., Kong, A.T., and Nesvizhskii, A.I. (2020). Philosopher: a versatile toolkit for shotgun proteomics data analysis. Nat. Methods 17, 869–870. 10.1038/s41592-020-0912-y.

75. Yu, F., Haynes, S.E., and Nesvizhskii, A.I. (2021). IonQuant Enables Accurate and Sensitive Label-Free Quantification With FDR-Controlled Match-Between-Runs. Mol. Cell. Proteomics 20, 100077. 10.1016/j.mcpro.2021.100077.

76. Hsiao, Y., Zhang, H., Li, G.X., Deng, Y., Yu, F., Valipour Kahrood, H., Steele, J.R., Schittenhelm, R.B., and Nesvizhskii, A.I. (2024). Analysis and Visualization of Quantitative Proteomics Data Using FragPipe-Analyst. J. Proteome Res. 23, 4303– 4315. 10.1021/acs.jproteome.4c00294.

77. Bernhardt, M., Cruz-Garcia, Y., Rech, A., Meierjohann, S., Erhard, F., Schilling, B., and Schlosser, A. (2022). Extending the Mass Spectrometry-Detectable Landscape of MHC Peptides by Use of Restricted Access Material. Anal. Chem. 94, 14214–14222. 10.1021/acs.analchem.2c02198.

78. Chong, C., Marino, F., Pak, H., Racle, J., Daniel, R.T., Müller, M., Gfeller, D., Coukos, G., and Bassani-Sternberg, M. (2018). High-throughput and Sensitive Immunopeptidomics Platform Reveals Profound Interferonγ-Mediated Remodeling of the Human Leukocyte Antigen (HLA) Ligandome. Mol. Cell. Proteomics 17, 533–548. 10.1074/mcp.TIR117.000383.

79. Erhard, F., Dölken, L., Schilling, B., and Schlosser, A. (2020). Identification of the Cryptic HLA-I Immunopeptidome. Cancer Immunol. Res. 8, 1018–1026. 10.1158/2326-6066.CIR-19-0886.

80. Bernhardt, M., Rech, A., Berthold, M., Lappe, M., Herbel, J.-N., Erhard, F., Paschen, A., Schilling, B., and Schlosser, A. (2024). SILAC-based quantification reveals modulation of the immunopeptidome in BRAF and MEK inhibitor sensitive and resistant melanoma cells. Front. Immunol. 15, 1490821. 10.3389/fimmu.2024.1490821.

81. Cimen Bozkus, C., Blazquez, A.B., Enokida, T., and Bhardwaj, N. (2021). A T-cell-based immunogenicity protocol for evaluating human antigen-specific responses. STAR Protoc. 2, 100758. 10.1016/j.xpro.2021.100758.

82. Deutsch, E.W., Csordas, A., Sun, Z., Jarnuczak, A., Perez-Riverol, Y., Ternent, T., Campbell, D.S., Bernal-Llinares, M., Okuda, S., Kawano, S., et al. (2017). The ProteomeXchange consortium in 2017: Supporting the cultural change in proteomics public data deposition. Nucleic Acids Res. 45, D1100–D1106. 10.1093/nar/gkw936.

83. Perez-Riverol, Y., Csordas, A., Bai, J., Bernal-Llinares, M., Hewapathirana, S., Kundu, D.J., Inuganti, A., Griss, J., Mayer, G., Eisenacher, M., et al. (2019). The PRIDE database and related tools and resources in 2019: Improving support for quantification data. Nucleic Acids Res. 47, D442–D450. 10.1093/nar/gky1106.

